# Refining the relaxometric constant in susceptibility source separation

**DOI:** 10.64898/2026.12.11.773457

**Authors:** Taechang Kim, Niklas Kuegler, Shir Filo, Agnieszka Z. Burzynska, Kerrin J. Pine, Pierre-Louis Bazin, Mikhail Zubkov, Aurora Gasparello, Puneet Talwar, Gilles Vanderwalle, Guenther Grabner, Verena Endmayr, Simon Hametner, Nikolaus Weiskopf, Jongho Lee, Evgeniya Kirilina

## Abstract

Magnetic susceptibility source separation is a recently introduced neuroimaging technique that enables the quantitative mapping of paramagnetic and diamagnetic brain tissue components, primarily associated with iron and myelin, respectively. The relaxometric constants (*D_r_*_,*para*_ and *D_r_*_,*dia*_) are essential hyperparameters which link the tissue susceptibility of paramagnetic and diamagnetic components to the reversible transverse relaxation rate. In conventional source separation methods, relaxometric constants have been estimated empirically using linear regression based on the assumptions that the constants for paramagnetic and diamagnetic tissue components are identical and that deep gray matter regions have negligible diamagnetic myelin contribution. In this study, we refined the relaxometric constants by revisiting these assumptions. First, effective ranges of *D_r_*_,*para*_ and *D_r_*_,*dia*_ were estimated by translating previously reported *post mortem* tissue qMRI-histology relationships to *in vivo* conditions. Second, a new multivariate regression model was proposed to estimate *D_r_*_,*para*_ by incorporating a myelin-sensitive quantitative MRI parameter to explicitly account for the myelin contribution. The regression was performed using weighted orthogonal distance regression. The proposed approach was evaluated using four datasets (total of 80 participants) acquired at 3T and 7T across different sites. The multivariate regression consistently yielded lower *D_r_*_,*para*_ values than those obtained using the conventional linear regression across datasets, with an average reduction of 34.3 ± 7.5%. The refined *D_r_*_,*para*_ values were around 54 Hz/ppm at 3T (52.4, 49.0, and 60.8 Hz/ppm for the three datasets) and 202.3 Hz/ppm at 7T, landing within the effective ranges. Using these refined *D_r_*_,*para*_ values, susceptibility source separation produced more biologically plausible *χ_dia_* maps, particularly in myelin-rich deep gray matter regions where conventional reconstruction yielded near-zero values. The improved *χ_dia_* maps showed better qualitative agreement with histological myelin stains and stronger quantitative correlation with magnetization transfer-based myelin-sensitive markers. This refinement enables the application of susceptibility source separation for subcortical myelin assessment, including investigations of demyelination in neurodegenerative disorders and aging.

## 1. Introduction

Magnetic susceptibility source separation is a recently introduced neuroimaging technique that enables the quantitative mapping of paramagnetic and diamagnetic tissue components.^1–5^ In the brain, it has the potential to provide quantitative information on iron and myelin – the primary paramagnetic and diamagnetic components of human brain tissue, respectively. Iron and myelin play essential roles in maintaining normal brain functions.^6,7^ Their whole-brain distributions, as well as age– and pathology-related alterations, are highly relevant for understanding brain development, aging, and neurodegeneration.^8,9^ For example, myelin loss and iron accumulation have been associated with neurodegenerative diseases such as Parkinson’s disease, Alzheimer’s disease, and multiple sclerosis.^10–14^ Accordingly, susceptibility source separation provides a promising approach for the quantitative mapping of iron and myelin, with strong potential for a variety of clinical and neuroscientific applications.^15–20^

Susceptibility source separation is based on a biophysical model that combines complementary information derived from quantitative susceptibility mapping (QSM) and the reversible transverse relaxation rate (*R*_2_^′^).^1,21^ It relies on the distinct linear dependences of QSM and *R*_2_^′^ on susceptibility of paramagnetic and diamagnetic tissue components.^22^ While *R*_2_^′^ exhibits a positive linear dependence on both components, QSM is positively associated with the paramagnetic components but negatively associated with the diamagnetic components.^23–25^ By leveraging these distinct dependencies, susceptibility source separation reconstructs separate maps of paramagnetic and diamagnetic tissue components.

A susceptibility source separation method requires knowledge of the relaxometric constants (*D_r_*_,*para*_ and *D_r_*_,*dia*_), which link the bulk susceptibility of paramagnetic and diamagnetic tissue components to *R*_2_^′^.^1,22^ In the static dephasing theory, which assumes compartmentalized paramagnetic and diamagnetic tissue components, negligible diffusion, and sufficiently large susceptibility-induced local field variations, the relaxometric constants can be analytically derived based on the geometry of inclusions.^22^ For example, for spherical inclusions (e.g., iron-rich cells) or randomly oriented cylindrical inclusions (e.g., myelinated fibers), these values at 3T are equal to 324 and 267 Hz/ppm, respectively, and are linearly dependent on magnetic field strength. However, for most tissue components, diffusion-induced spin motion drives the signal behavior away from the static dephasing regime toward the motional narrowing regime.^26–28^ In this regime, the relaxometric constants are no longer determined solely by inclusion geometry, but are additionally modulated by tissue diffusion properties.^26,29^ Moreover, only part of the paramagnetic iron in brain tissue is compartmentalized and another part diffusely distributed, violating the assumption that susceptibility components are confined to localized inclusions.^30–33^ These factors cause the relaxometric constants in brain tissue to deviate from the theoretical values derived under the static dephasing theory.

In conventional susceptibility source separation, the relaxometric constants have typically been empirically estimated based on several assumptions.^1,34,35^ The relaxometric constants have been treated as identical for paramagnetic and diamagnetic sources. They have also been assumed to be spatially invariant across tissue types and constant across individuals, regardless of pathological alterations or age-related changes.^1^ Additionally, *R*_2_^′^ and QSM in deep gray matter regions of human brains have been considered to be predominantly influenced by iron with negligible myelin contribution. Under these assumptions, *D_r_*_,*para*_ could be estimated through linear regression between QSM and *R*_2_^′^ values within these regions,^1,34,35^ while *D_r_*_,*dia*_ was assumed to be equal to *D_r_*_,*para*_. However, some deep gray matter structures such as the globus pallidus and red nucleus are highly myelinated,^25,36^ and neglecting this myelin contribution biases the estimation of *D_r_*_,*para*_. This bias can subsequently affect susceptibility source separation outcomes, creating near-zero diamagnetic susceptibility source estimates in these regions, which are inconsistent with known myelin distributions.

Furthermore, given that iron and myelin exhibit substantially different microstructural characteristics,^37^ their corresponding relaxometric constants are unlikely to be identical. Recent studies have started to challenge the spatial and inter-individual invariance of the relaxometric constant,^4,29,38^ while the assumption that paramagnetic and diamagnetic susceptibility components share an identical relaxometric constant remains largely unexplored.

In this work, we refine the relaxometric constants associated with paramagnetic and diamagnetic tissue components under the assumption that they are distinct. First, effective ranges of *D_r_*_,*para*_ and *D_r_*_,*dia*_ are defined based on a previous *post mortem* study which relates *R*_2_^∗^ and magnetic susceptibility to iron and myelin concentrations using multivariate linear models.^39^ Second, we propose a new multivariate regression framework which improves *D_r_*_,*para*_ estimation by explicitly accounting for the contribution of myelin. The effectiveness of the refinement is demonstrated by comparing susceptibility source separation maps reconstructed using the previously reported and refined constants. These maps are assessed against histological stains and myelin-sensitive qMRI parameters for qualitative and quantitative evaluation, respectively. Additionally, simulations are performed to examine the effect of the relaxometric constants on susceptibility source separation and to support the validity of the refined constants.

## 2. Theory

In this section, the mathematical formulations used to refine the relaxometric constants are described. First, effective ranges of *D_r_*_,*para*_ and *D_r_*_,*dia*_ are empirically derived. Second, a multivariate regression model is formulated for estimating *D_r_*_,*para*_. Here, *D_r_*_,*para*_ and *D_r_*_,*dia*_ are assumed to be distinct parameters while remaining spatially invariant and inter-individually consistent within the brain.

The empirical relationship between *R*_2_^′^ and susceptibility components can be expressed as

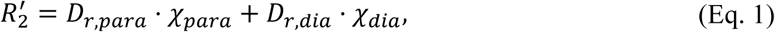

and the total magnetic susceptibility (*χ*) measured by QSM is given by

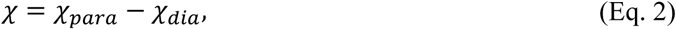

where *χ_para_* and *χ_dia_* denote the absolute paramagnetic and diamagnetic susceptibility, respectively.^1,21^

### 2.1 Estimation of effective relaxometric constant ranges from *post mortem* qMRI relationships with tissue iron and myelin

In this section, literature-based reference intervals for assessing the plausibility of *D_r_*_,*para*_ and *D_r_*_,*dia*_ estimates are empirically derived. These intervals are hereafter referred to as the “effective ranges”. They are based on the work by Stueber et al.^39^ assuming myelin and iron are main contributors to diamagnetic and paramagnetic susceptibility, respectively. In that study, the measures of iron ([*Fe*]) and myelin concentrations ([*Myl*]), obtained using proton-induced X-ray emission, were related to the MR-derived parameters *R*_2_^∗^ and *χ* acquired at 7T. This analysis was performed using formalin-fixed *post mortem* human brain tissue. The multivariate linear relationships were expressed as:

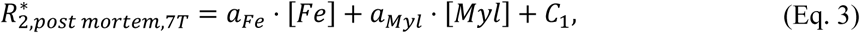

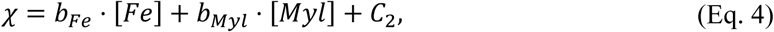

where *a_Fe_* and *a_Myl_* represent the regression coefficients describing the contributions of iron and myelin to *R*_2_^∗^, and *C*_1_ denotes the intercept term in *R*_2_^∗^ which neither depends on iron nor myelin. *b_Fe_*, *b_Myl_*, and *C*_2_ are the corresponding coefficients and intercept term for *χ*.

To estimate relaxometric constants under the most broadly used *in vivo* conditions at 3T, the 7T *post mortem R*_2_^∗^ model from Stueber et al.^39^ (Eq. 3) needs to be transformed into an *in vivo R*_2_^′^ model at 3T.

Since no single dataset provides paired data between *post mortem* 7T and *in vivo* 3T, this translation is decomposed into three steps, each bridging one difference: between magnetic field strengths, between *post mortem* and *in vivo* measurements, and between *R*_2_^∗^ and *R*_2_^′^. Each step is described by an empirical linear model estimated from paired measurements in available datasets^35,40^:

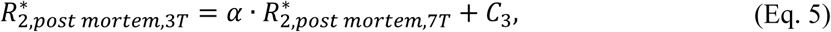

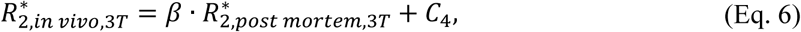

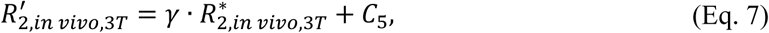

where *α*, *β*, and *γ* denote the scaling factors of each empirical model. By applying these transformations, Eq. 3 can be reformulated as:

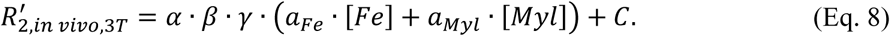

Under the additional assumptions that total magnetic susceptibility is identical between 3T and 7T and between *post mortem* and *in vivo* conditions, and that iron and myelin fully explain the paramagnetic and diamagnetic susceptibility components (i.e., *χ_para_* = *b_Fe_* ⋅ [*Fe*] and *χ_dia_* = −*b_Myl_* ⋅ [*Myl*]), the relaxometric constants can be expressed from Eqs. 1 and 8 as follows:

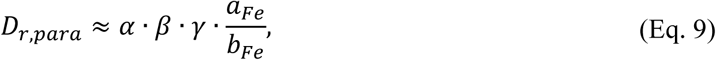

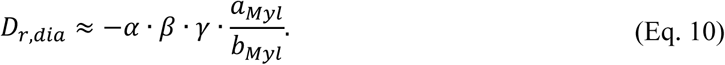

The effective ranges of the relaxometric constants at 3T *in vivo* are defined as the 95% confidence intervals for *D_r_*_,*para*_ and *D_r_*_,*dia*_ estimated using Eqs. 9 and 10. These intervals were calculated through error propagation, accounting for the standard errors of *a_Fe_*, *a_Myl_*, *b_Fe_*, and *b_Myl_* reported by Stueber et al., as well as those in *α*, *β*, and *γ* (see Appendix A.1). The effective ranges at 7T *in vivo* are estimated using *β* and *γ* obtained from 7T data, whereas *α* is not required since no field-strength translation is needed. The resulting effective ranges serve as reference intervals for evaluating the plausibility of the relaxometric constants at 3T and 7T estimated in this study.

### 2.2 Multivariate regression model for estimating relaxometric constant

In this section, a multivariate regression model is introduced to improve the conventional estimation of the relaxometric constant. The proposed model allows the estimation of *D_r_*_,*para*_, while *D_r_*_,*dia*_ cannot be directly estimated within this framework.

Conventionally, *D_r_*_,*para*_ was estimated through linear regression between *R*_2_^′^ and *χ* within deep gray matter regions, based on the assumption that *χ_dia_*, which primarily reflects myelin, is negligible in these regions (see Eqs. 1 and 2).^1,34,35^ In contrast, the proposed multivariate regression incorporates an additional myelin-sensitive quantitative MRI parameter (*I_myelin_*) to account for non-negligible myelin contributions. This parameter (e.g., magnetization transfer-based imaging) is expected to reflect myelin content while being relatively insensitive to paramagnetic tissue components such as iron. An empirical linear relationship between *I_myelin_* and *χ_dia_* is assumed:

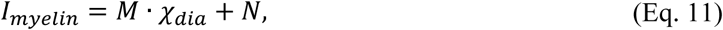

with *M* and *N* as scalar coefficients.

By substituting Eqs. 2 and 11 into Eq. 1, the expression of *R*_2_^′^ can be reformulated as

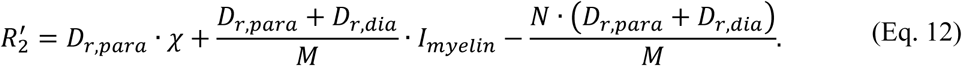

This formulation expresses *R*_2_^′^ as a linear combination of *χ* and *I_myelin_*, in which *D_r_*_,*para*_ appears as the coefficient of *χ*. Therefore, by fitting Eq. 12 to experimental data, *D_r_*_,*para*_ can be directly determined, independently of *M* and *N*. In contrast, *D_r_*_,*dia*_ cannot be determined, because it is coupled with *M* and *N* in the remaining coefficients of the regression model. The same approach cannot be translated to estimation of *D_r_*_,*dia*_ due to the absence of qMRI parameters exclusively sensitive to iron but not myelin.

This regression is performed using weighted orthogonal distance regression (ODR), since all variables included in the regression model (i.e., *R*_2_^′^, *χ*, and *I_myelin_*) are subject to measurement error (see Appendix A.2). Measurements from both deep gray matter and white matter regions are used to improve the robustness of the fit.

## 3. Method

### 3.1 Data acquisition

Four *in vivo* datasets were used in this study, including three 3T and one 7T datasets acquired at four different sites: Seoul National University (SNU, 3T),^35,41^ Max Planck Institute for Human Cognitive and Brain Sciences (MPI-CBS, 3T), Colorado State University (CSU, 3T),^42–44^ and University of Liege (ULiege, 7T).^45^ The MPI-CBS and ULiege datasets were acquired as part of the HISTOPARK project (https://www.cbs.mpg.de/neurophysics/third-party-funding/histopark). The datasets were selected to include young adult cohorts with comparable age distributions across sites. An overview of the datasets is illustrated in Fig. 1, and detailed acquisition parameters for all datasets are summarized in Table S1. The study was approved by the institutional review boards at each institution: IRB No. 2509/004-024 and No. E2512/004-006 (Institutional review board of Seoul National University), #187/22ek (Ethics board of Medical Faculty, University of Leipzig), protocol #2689 and #2710 (Institutional review board of Colorado State University), and #2022/05 (Faculty-Hospital ethics committee of University of Liège).

**Figure 1.**
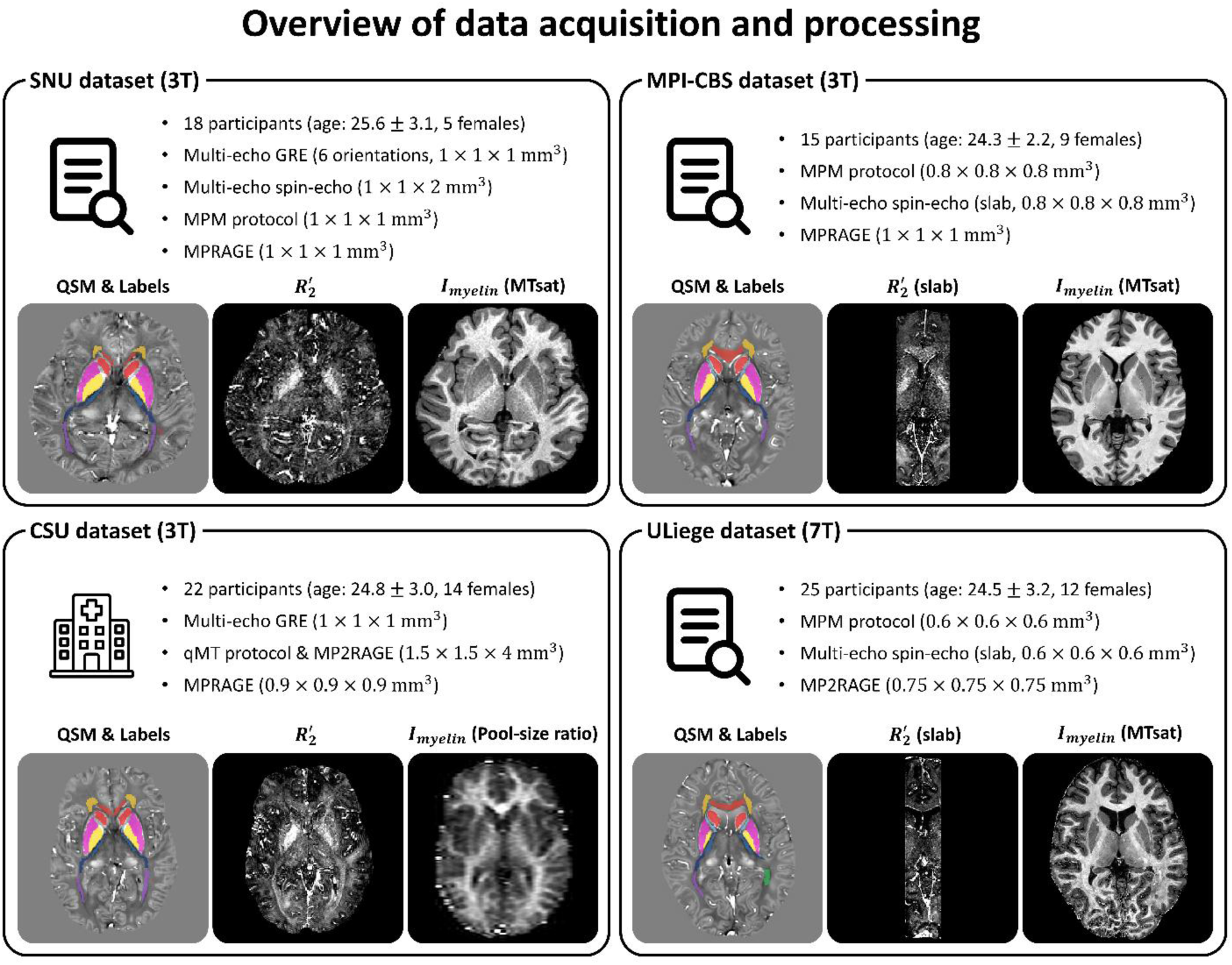
Overview of data acquisition and processing. Four datasets acquired across four imaging sites and across field strengths were utilized: SNU, MPI-CBS, and CSU datasets at 3T and ULiege dataset at 7T.

The SNU dataset consisted of 18 participants (age: 25.6 ± 3.1 years, mean ± std; 5 females). MRI data were acquired using Siemens Tim Trio and Cima.X systems (Siemens Healthineers, Erlangen, Germany). The acquisition included 3D multi-echo gradient echo (GRE) data in six head orientations, 2D multi-echo spin echo (SE) data in a single head orientation, and T1-weighted images obtained using an MPRAGE sequence. The multi-echo GRE and MPRAGE data were acquired at a resolution of 1 × 1 × 1 mm^3^, whereas the 2D multi-echo SE data were acquired with an in-plane resolution of 1 × 1 mm^2^ and a slice thickness of 2 mm. Of these subjects, 12 subjects (age: 24.8 ± 2.0 years; 2 females) were additionally scanned at 1 × 1 × 1 mm^3^ using a multi-parameter mapping (MPM) protocol, including multi-echo proton density (PD)-weighted, T1-weighted, and MT-weighted fast low angle shot (FLASH) acquisitions, as well as a turbo flash (TFL) sequence for B1 mapping.^46^

For the MPI-CBS dataset, 15 participants (age: 24.3 ± 2.2 years; 9 females) were scanned using a Siemens Prisma system (Siemens Healthineers, Erlangen, Germany). This dataset included high-resolution MPM data acquired at 0.8 × 0.8 × 0.8 mm^3^ resolution. The multi-echo SE data were acquired as a 40 mm slab with an in-plane resolution of 0.8 × 0.8 mm^2^ and a slice thickness of 0.8 mm. T1-weighted images were acquired using an MPRAGE sequence at 1 × 1 × 1 mm^3^ and an actual flip angle imaging (AFI) sequence was acquired at a resolution of 4.0 × 4.0 × 4.0 mm^3^.^47^

The CSU dataset included 22 participants (age: 24.8 ± 3.0 years; 14 females) scanned by a Siemens Skyra system (Siemens Healthineers, Erlangen, Germany). The protocol consisted of a 3D multi-echo GRE acquisition in a single head orientation at 1 × 1 × 1 mm^3^ resolution and a T1-weighted image from MPRAGE at 0.9 × 0.9 × 0.9 mm^3^. In addition, a quantitative MT (qMT) sequence implemented using segmented EPI readout variable flip-angle MT (EP-vfMT)^48,49^ and MP2RAGE data for *R*_1_ mapping were acquired at 1.5 × 1.5 × 4 mm^3^.

The ULiege dataset comprised 25 participants (age: 24.5 ± 3.2 years; 12 females) scanned at 7T using a Siemens Terra system (Siemens Healthineers, Erlangen, Germany). High-resolution MPM data were acquired at an isotropic resolution of 0.6 × 0.6 × 0.6 mm^3^. The 2D multi-echo SE data were acquired as a 30 mm slab with an in-plane resolution of 0.6 × 0.6 mm^2^ and a slice thickness of 0.6 mm. T1-weighted images were obtained using an MP2RAGE sequence at 0.75 × 0.75 × 0.75 mm^3^ resolution and AFI images with a resolution of 4.0 × 4.0 × 4.0 mm^3^ were obtained for B1 mapping.

Histological iron– and myelin-stained images were used for qualitative comparison. These images were obtained from a whole *post mortem* brain of an 88-year-old female donor.^50^ Iron and myelin staining were performed using diaminobenzidine-enhanced Turnbull blue (TBB) and Luxol fast blue with periodic acid-Schiff (LFB-PAS) methods, respectively. Detailed tissue preparation and staining procedures are described in a previous study.^50^ Ethical approval for the use of the *post mortem* data was granted by the local ethics committee of the Medical University of Vienna (EK Nr. 1727/2014).

### 3.2 Data processing

Data processing was performed to generate the quantitative maps (i.e., QSM, *R*_2_^′^, and myelin-sensitive qMRI parameter) and region of interest (ROI) labels required for relaxometric constant estimation (Fig. 1). The processing pipeline consisted of raw data reconstruction, QSM reconstruction, *R*_2_^′^ mapping, myelin-sensitive qMRI parameter mapping, and ROI label definition. Details of each processing step are described in the following subsections.

#### 3.2.1 Raw data reconstruction

For the SNU dataset, the multi-echo GRE data, the FLASH acquisitions from the MPM protocol, and the multi-echo SE data were reconstructed from undersampled k-space data using generalized autocalibrating partially parallel acquisitions (GRAPPA).^51^ Multi-coil channel data were then combined using the sum-of-squares method for magnitude images and MCPC-3D for phase images.^52^

For the MPI-CBS and ULiege datasets, the FLASH acquisitions were reconstructed from k-space data, whereas the multi-echo SE data were processed from vendor-reconstructed DICOM images. The k-space FLASH data were reconstructed using Autocalibrated Low-Rank Modeling of Local k-Space Neighborhoods (AC-LORAKS).^53,54^ Coil combination for magnitude and phase images was then performed using the sum-of-squares method and MCPC-3D-S, respectively.^55^ The reconstructed images were denoised in the complex domain using an LC-PCA algorithm,^56^ and subsequently corrected for geometric distortions due to gradient nonlinearity.^57,58^ The multi-echo SE DICOM data were denoised using MP-PCA,^59^ followed by noise magnitude bias correction to account for noise-related bias in low SNR combined multichannel data.^60,61^

For the CSU dataset, vendor-reconstructed coil-combined magnitude and phase DICOM images of the multi-echo GRE data were used for processing because k-space data were not available.

#### 3.2.2 QSM reconstruction

For all datasets, a common phase processing pipeline was applied, following the QSM consensus guideline.^62^ A brain mask was extracted from the first-echo magnitude image of the multi-echo GRE data using the brain extraction tool implemented in FSL.^63,64^ Phase images from the multi-echo GRE data were unwrapped using ROMEO with phase-offset correction,^65^ and subsequently combined using SNR-based weighted echo averaging.^66^ Background field removal using V-SHARP was then applied, creating a local field map.^67,68^

For the SNU dataset, a QSM map was reconstructed using the COSMOS algorithm,^69^ with local field maps from each head orientation registered to the first head orientation using FSL FLIRT.^70,71^ In contrast, QSM maps for the other datasets were reconstructed using QSMnet.^72,73^ For the MPI-CBS and ULiege datasets, QSM maps were reconstructed independently for each FLASH acquisition in the MPM protocol, co-registered to the PD-weighted image using FSL FLIRT, and subsequently averaged. All QSM maps were zero-referenced to the mean susceptibility of cerebrospinal fluid (CSF).

#### 3.2.3 *R*_2_^′^ **mapping**

For the SNU, MPI-CBS, and ULiege datasets, which included multi-echo SE data, the *R*_2_^′^ map was generated by subtracting the *R*_2_ map from the *R*_2_^∗^ map. In the SNU dataset, the *R*_2_^∗^ map was estimated using the auto-regressive on linear operations (ARLO) method,^74^ and the *R*_2_ map was generated using a dictionary-matching approach. This dictionary was simulated using the StimFit toolbox with timing parameters and RF pulse shapes from the actual pulse sequence.^75,76^ In the MPI-CBS and ULiege datasets, the *R*_2_^∗^ map was obtained using ESTATICS with weighted least squares regression from the three FLASH acquisitions in the MPM protocol using the hMRI toolbox.^77–79^ The *R*_2_ map was also estimated using a dictionary-matching approach, with the signal dictionary generated by simulating signal response curves from the pulse sequence parameters in PyMRItools based on the EMC framework.^80,81^ Correction for radiofrequency transmit (B1+) inhomogeneity was applied by using the AFI-derived B1 map calculated by the hMRI toolbox. As the multi-echo SE data in these datasets were acquired in a slab, the resulting *R*_2_ and *R*_2_^′^ maps were limited to the corresponding slab coverage.

For the CSU dataset, which did not include multi-echo SE data, the *R*_2_^′^ map was estimated using R2PRIMEnet,^35^ a deep learning-based method that directly predicts *R*_2_^′^ from the *R*_2_^∗^ map. The *R*_2_^∗^ map was estimated using the ARLO method.

#### 3.2.4 Myelin-sensitive qMRI parameter mapping

MT-based maps were used as myelin-sensitive qMRI parameters, based on the assumption that the magnetization transfer primarily depends on macromolecular content associated with myelin and is not influenced by tissue iron content. The SNU, MPI-CBS, and ULiege datasets used the MT saturation (MTsat) map derived from the MPM protocol, whereas the CSU dataset used the pool-size ratio (PSR) map derived from the qMT sequence. Both parameters have been reported to show linear relationships with myelin content,^82,83^ satisfying the assumptions in Eq. 11.

The MTsat map was reconstructed from three differently weighted FLASH magnitude images using the hMRI toolbox.^79,84,85^ The FLASH acquisitions used parallel RF transmission (pTx), and B1+ inhomogeneity was corrected using a B1 map derived from an AFI sequence acquired with the same pTx pulses. The MT-weighted FLASH acquisition employed a vendor-provided off-resonance MT-preparation pulse with single-channel RF transmission (sTx). To account for B1+ inhomogeneity associated with the MT-preparation pulse, an additional AFI acquisition was performed under sTx conditions. These corrections were incorporated into the estimation of qMRI parameters, including MTsat, using the linear model implemented in the hMRI toolbox.^86^

The qMT data, comprising multi-flip-angle magnitude images, were processed together with the *R*_1_ map from MP2RAGE using the qMRLab toolbox to derive the PSR map.^87,88^

#### 3.2.5 ROI label definition

Deep gray matter and white matter ROIs were defined using *χ*-separation atlas-based labels (Fig. S1).^89^ For each dataset, a T1-weighted image obtained from an MPRAGE or MP2RAGE acquisition was registered to the GRE data using FSL FLIRT, and linearly combined with the QSM map to generate a hybrid image.^89,90^ Using this hybrid image, a deformation field between the subject and template space was calculated via nonlinear registration implemented in ANTs.^91^ The ROI labels were then transformed into each subject’s native space.

For the MPI-CBS and ULiege datasets, deep gray matter ROIs were further refined by taking the intersection between the atlas-based labels and additional subcortical parcellations. These parcellations were obtained by applying MASSP 2.0 to quantitative parameter maps from the MPM protocol (i.e., *R*_2_^∗^, *R*_1_, PD, MTsat, and QSM).^92,93^ ROI labels outside the slab coverage of the *R*_2_^′^ map were excluded from subsequent analyses.

To minimize vessel-related bias in the quantitative maps, vessel voxels identified using vessel segmentation were removed from all ROI labels.^94^

### 3.3 Estimation of *D_r_*_,*para*_

*D_r_*_,*para*_ was estimated separately for each dataset using both the conventional linear regression and the proposed multivariate regression models. In contrast to previous studies that constrained the regression to pass through the origin,^1,34,35^ the conventional linear regression in this study included an intercept term to reduce the dependence of the estimated slope on QSM referencing.

For these regression analyses, participants exhibiting severe artifacts in *R*_2_^′^ map or myelin-sensitive MT imaging due to motion or B1 inhomogeneity were excluded (SNU: one participant, ULiege: eight participants, and CSU: one participant). For each subject, mean QSM, *R*_2_^′^, and myelin-sensitive MT imaging values were extracted within the predefined ROIs. The conventional linear regression used QSM and *R*_2_^′^ measurements from the deep gray matter ROIs only, whereas the proposed multivariate regression used QSM, *R*_2_^′^, and myelin-sensitive MT imaging measurements from both deep gray matter and white matter ROIs for improved robustness of the regression (Fig. 2a).

**Figure 2.**
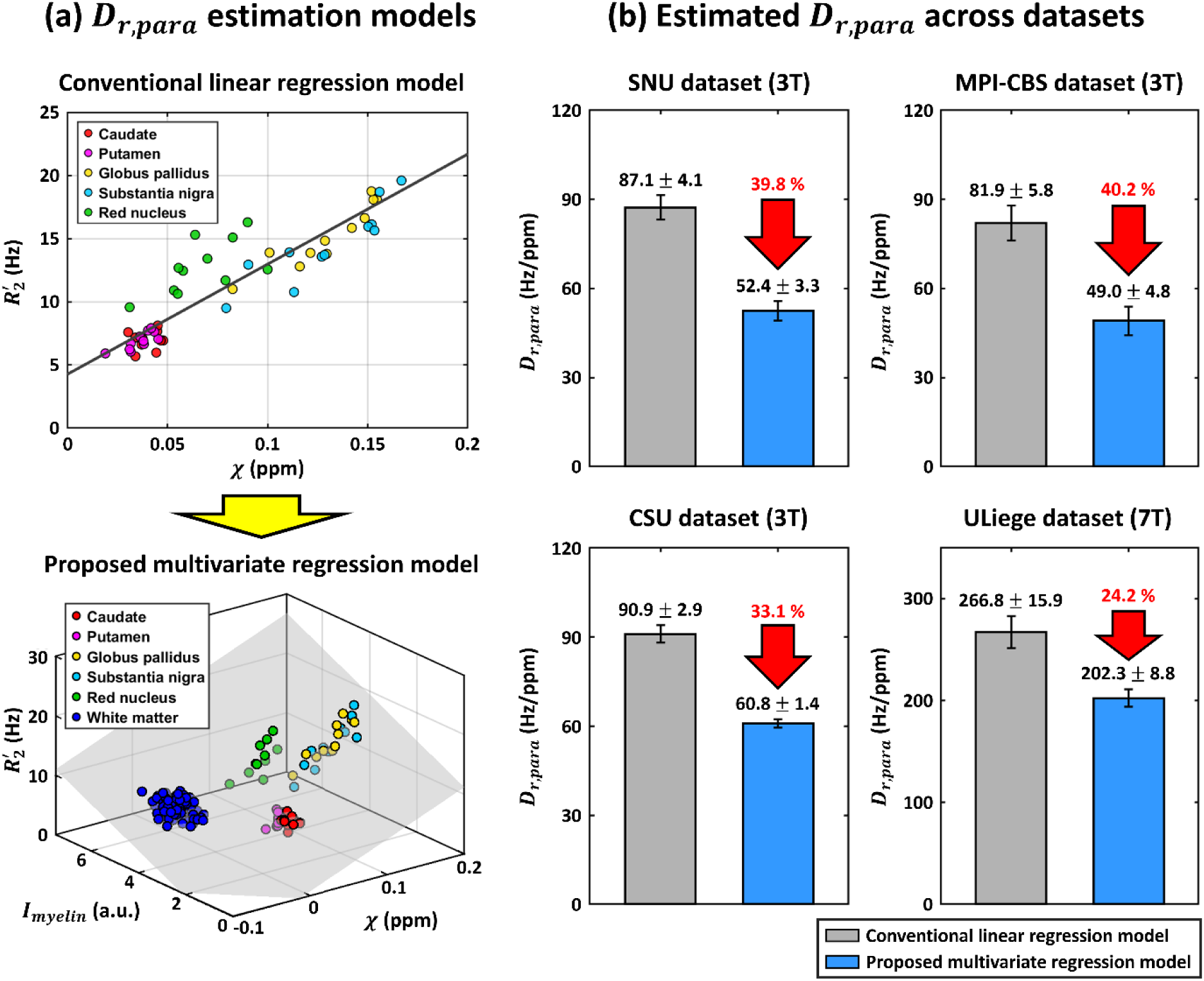
(a) *D_r_*_,*para*_ estimation models. In the conventional linear regression model, *D_r_*_,*para*_ was estimated as the slope of a linear fit between magnetic susceptibility (*χ*) and *R*_2_^′^ in deep gray matter regions of interest (ROIs). In contrast, the proposed multivariate regression model jointly fits *R*_2_^′^, *χ*, and a myelin-sensitive qMRI parameter (*I_myelin_*) across both deep gray matter and white matter ROIs, estimating *D_r_*_,*para*_ as the regression coefficient associated with *χ*. Both models were fitted using weighted orthogonal distance regression. (b) Estimated *D_r_*_,*para*_ across datasets. Compared with the conventional linear regression model, the proposed multivariate regression consistently yields reduced *D_r_*_,*para*_ values across all datasets at both 3T and 7T field strengths.

Both regression models were fitted using weighted ODR (see Appendix A.2). In the weighted ODR, the errors of *R*_2_^′^, QSM, and myelin-sensitive MT imaging measurements were normalized by their error standard deviations (SD). These SDs were set to the test-retest SDs, i.e., the within-subject SDs of ROI mean values across repeated scans, pooled over subjects and ROIs (see Table S2). The standard errors of the estimated *D_r_*_,*para*_ values were calculated using subject-level bootstrapping with 2000 resamples to account for the dependence among ROI measurements within each subject. In each iteration, subjects were randomly resampled with replacement, and the regression models were refitted. The SDs of the resulting bootstrap estimates were used as the standard errors of *D_r_*_,*para*_.

### 3.4 Comparison of susceptibility source separation with previously reported and refined relaxometric constants

Susceptibility source separation results, *χ_para_* and *χ_dia_* maps, reconstructed with the previously reported and the refined relaxometric constants were compared qualitatively and quantitatively using the SNU dataset at 3T and the ULiege dataset at 7T. For the previously reported constants at 3T, both *D_r_*_,*para*_ and *D_r_*_,*dia*_ were set to 114 Hz/ppm.^34,35^ Since no previously reported value is available at 7T, both constants were set to the *D_r_*_,*para*_ value estimated by the conventional linear regression in this study for the ULiege dataset. For the refined constants, *D_r_*_,*para*_ was set to the value estimated by the proposed multivariate regression, and *D_r_*_,*dia*_ was set to the value estimated by the conventional linear regression in this study (see Discussion).

For the SNU dataset, susceptibility source maps were reconstructed using *χ*-sep-COSMOS, a multi-orientation *χ*-separation algorithm,^34^ whereas for the ULiege dataset, source maps were reconstructed using *χ* –sep-iLSQR, a single-orientation optimization-based *χ* –separation algorithm.^1^ Individual susceptibility source maps were transformed into the template space using the deformation field estimated during ROI label definition, and then averaged across subjects. Subject-wise and group-averaged *χ_para_* and *χ_dia_* maps obtained using the previously reported and refined constants were qualitatively compared with iron– and myelin-stained histological images from one whole-brain *ex vivo* sample.^50^ In addition, *χ_dia_* maps were quantitatively assessed by correlating them with MTsat within deep gray matter and white matter ROIs.

### 3.5 Simulation of relaxometric constant effects on susceptibility source separation

To systematically investigate the effects of *D_r_*_,*para*_ and *D_r_*_,*dia*_ values on results of susceptibility source separation, a simulation study was performed at 3T. *χ*-separation was conducted across a wide range of independent *D_r_*_,*para*_ and *D_r_*_,*dia*_ values, and the resulting changes in *χ_para_* and *χ_dia_* were analyzed as functions of both relaxometric constants within each ROI.

The simulation used data from all 18 subjects in the SNU dataset. The values of *D_r_*_,*para*_ and *D_r_*_,*dia*_ were sampled from 40 to 180 Hz/ppm with an increment of 10 Hz/ppm, covering the effective range of *D_r_*_,*para*_ and *D_r_*_,*dia*_. For each combination, *χ* –sep-COSMOS was applied without zero-truncation to negative susceptibility values.^34^ The resulting *χ_para_* and *χ_dia_* maps were registered to the template space, and group-averaged maps were generated for each relaxometric constant combination. The trends of *χ_para_* and *χ_dia_* across the explored ranges of *D_r_*_,*para*_ and *D_r_*_,*dia*_ were then examined within the deep gray matter and white matter ROIs.

## 4. Results

The *D_r_*_,*para*_ and *D_r_*_,*dia*_ at 3T were empirically derived from Eqs. 9 and 10 as 69.7 ± 9.0 Hz/ppm and 122.7 ± 18.9 Hz/ppm, respectively, yielding effective ranges of [52.0, 87.3] Hz/ppm for *D_r_*_,*para*_ and [85.6, 159.8] Hz/ppm for *D_r_*_,*dia*_. At 7T, *D_r_*_,*para*_ and *D_r_*_,*dia*_ were estimated to be 170.9 ± 22.8 Hz/ppm and 346.4 ± 69.8 Hz/ppm, respectively, yielding effective ranges of [126.1, 215.6] Hz/ppm and [209.6, 483.1] Hz/ppm. The estimated scaling factors, *α*, *β*, and *γ*, are reported in Table S3.

The *D_r_*_,*para*_ values estimated using the conventional linear regression and the proposed multivariate regression models across the four datasets are summarized in Fig. 2b. The refined *D_r_*_,*para*_ values ranged from 49.0 to 60.8 Hz/ppm across the three 3T datasets (SNU: 52.4 ± 3.3; MPI-CBS: 49.0 ± 4.8; CSU: 60.8 ± 1.4; fitted estimate ± standard error), with a mean of 54.1 ± 6.1 Hz/ppm (mean ± standard deviation across datasets). At 7T, the estimated *D_r_*_,*para*_ was 202.3 ± 8.8 Hz/ppm in the ULiege dataset. The proposed regression model consistently yielded lower *D_r_*_,*para*_ values than the conventional approach across all datasets, with an average reduction of 34.3 ± 7.5 %. The newly estimated *D_r_*_,*para*_ values fell within the effective ranges of *D_r_*_,*para*_, except for the MPI-CBS dataset, which landed slightly below the lower bound but within one standard error of it. In contrast, the estimates from the conventional linear regression exceeded the upper bounds in the CSU and ULiege datasets. The conventional estimates at 3T (SNU: 87.1 ± 4.1; MPI-CBS: 81.9 ± 5.8; CSU: 90.9 ± 2.9; Fig. 2b), with a mean of 86.6 ± 4.5 Hz/ppm, differed from the previously reported value of 114 Hz/ppm^34,35^ because the conventional linear regression in this study included an intercept term and was fitted using weighted ODR to account for measurement errors in each variable.

Figs. 3 and 4 present qualitative comparisons of *χ_para_* and *χ_dia_* maps reconstructed from the SNU dataset, including one representative participant and group-averaged results shown alongside histological staining images. The maps were reconstructed using the previously reported relaxometric constants (*D_r_*_,*para*_ = 114 Hz/ppm, *D_r_*_,*dia*_ = 114 Hz/ppm) and the refined constants (*D_r_*_,*para*_ = 52 Hz/ppm, *D_r_*_,*dia*_ = 87 Hz/ppm). The *χ_para_* maps exhibited a similar interregional pattern for the two different reconstructions, both qualitatively consistent with the iron-stained image (Fig. 3), although the refined constants resulted in increased mean susceptibility values (Table 1). For the *χ_dia_* maps, reconstruction using the refined constants revealed a more plausible myelin-related distribution, particularly in myelin-rich nuclei such as the globus pallidus (Figs. 4b and 4e), showing better agreement with the myelin stains (Figs. 4c and 4f). While the *χ_dia_* maps reconstructed using the previously reported constants showed values close to zero in these regions (Figs. 4a and 4d; Table 1), the refined constants yielded higher *χ_dia_* values. Notably, the laminar myelin structures within the globus pallidus were clearly preserved when using the refined constants (blue arrows in Figs. 4a-c).

**Figure 3.**
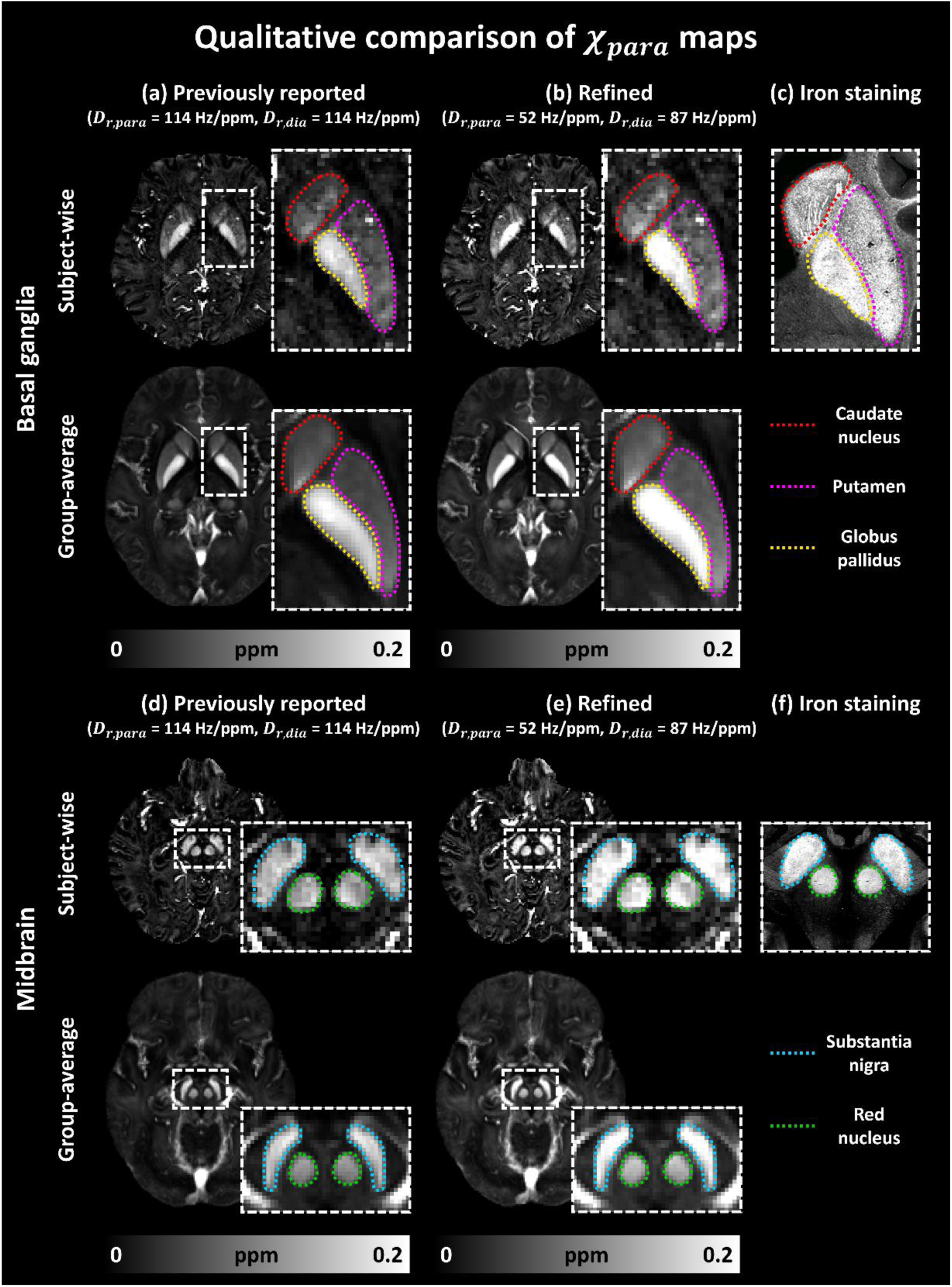
Comparison of *χ_para_* maps reconstructed using the previously reported and refined relaxometric constants in the SNU dataset (3T). Subject-wise and group-averaged *χ_para_* maps are shown for basal ganglia and midbrain regions. *χ_para_* maps reconstructed using the previously reported constants (*D_r_*_,*para*_ = 114 Hz/ppm, *D_r_*_,*dia*_ = 114 Hz/ppm; a and d) and the refined constants (*D_r_*_,*para*_ = 52 Hz/ppm, *D_r_*_,*dia*_ = 87 Hz/ppm; b and e) exhibit similar spatial contrast, while the refined constants result in increased susceptibility values. Both maps are consistent with the histological iron-stained image (c and f).

**Figure 4.**
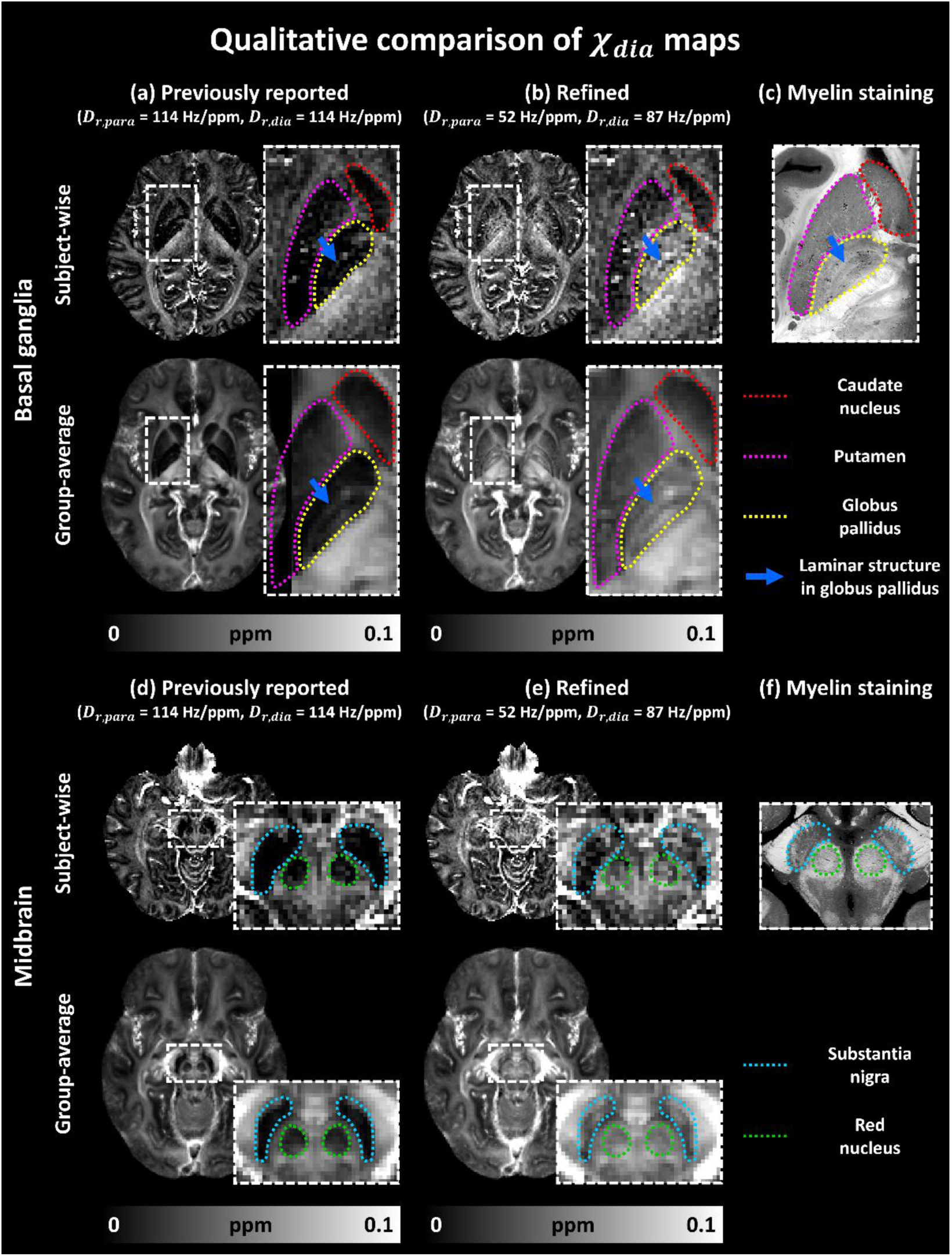
Comparison of *χ_dia_* maps reconstructed using the previously reported and refined relaxometric constants in the SNU dataset (3T). Subject-wise and group-averaged *χ_dia_* maps are shown for basal ganglia and midbrain regions. *χ_dia_* maps reconstructed using the refined constants (*D_r_*_,*para*_ = 52 Hz/ppm, *D_r_*_,*dia*_ = 87 Hz/ppm; b and e) exhibit good agreement with myelin staining (c and f), particularly within the globus pallidus, substantia nigra, and red nucleus. Notably, the laminar structure within the globus pallidus is well preserved when using the refined constants (blue arrows). In contrast, near-zero diamagnetic susceptibility values are observed in these regions when using the previously reported constants (*D_r_*_,*para*_ = 114 Hz/ppm, *D_r_*_,*dia*_ = 114 Hz/ppm; a and d). *χ_dia_* values reconstructed with the previously reported and refined constants were quantitatively compared with MTsat as a myelin-sensitive qMRI marker (Fig. 5). The *χ_dia_* values reconstructed using the previously reported constants showed a weak correlation with MTsat in deep gray matter nuclei, primarily due to near-zero values in these regions. In contrast, the refined constants increased *χ_dia_* values in nuclei with non-negligible myelin content. This led to an improvement in the coefficient of determination (*R*^2^) in deep gray matter from 0.25 to 0.66. In white matter ROIs, similar *R*^2^ values were observed for both reconstructions (0.38 vs. 0.43). Consequently, when all ROIs were considered together, the refined constants resulted in a stronger correlation between MTsat and *χ_dia_*, with *R^2^* increasing from 0.59 to 0.70.

**Table 1.** Mean susceptibility values of *χ_para_* and *χ_dia_* reconstructed using the previously reported and refined relaxometric constants in deep gray matter and white matter ROIs from the SNU dataset (3T). Mean and standard deviation were calculated across subject-wise ROI mean values. Relaxometric constants are reported in Hz/ppm.

|  | Mean susceptibility (ppm) |  |  |  |
|  | *χ<sub>para</sub>* |  | *χ<sub>dia</sub>* |  |
|  | Previously reported<br>(*D<sub>r,para</sub>* = 114,<br>*D<sub>r,dia</sub>* = 114) | Refined<br>(*D<sub>r,para</sub>* = 52,<br>*D<sub>r,dia</sub>* = 87) | Previously reported<br>(*D<sub>r,para</sub>* = 114,<br>*D<sub>r,dia</sub>* = 114) | Refined<br>(*D<sub>r,para</sub>* = 52,<br>*D<sub>r,dia</sub>* = 87) |
|---|---|---|---|---|
| Caudate | 0.054 ± 0.006 | 0.067 ± 0.008 | 0.006 ± 0.002 | 0.017 ± 0.003 |
| Putamen | 0.055 ± 0.009 | 0.069 ± 0.011 | 0.010 ± 0.002 | 0.023 ± 0.003 |
| Globus pallidus | 0.143 ± 0.020 | 0.179 ± 0.025 | 0.006 ± 0.002 | 0.037 ± 0.009 |
| Substantia nigra | 0.146 ± 0.024 | 0.181 ± 0.031 | 0.005 ± 0.002 | 0.035 ± 0.009 |
| Red nucleus | 0.100 ± 0.020 | 0.127 ± 0.026 | 0.016 ± 0.005 | 0.044 ± 0.008 |
| White matter | 0.020 ± 0.003 | 0.028 ± 0.003 | 0.041 ± 0.005 | 0.050 ± 0.005 |

Similar trends were also observed in the 7T ULiege dataset (Figs. S2 and S3, and Table S4). However, structural details appeared slightly less distinct, which may be partly attributable to susceptibility underestimation associated with slab-limited coverage and finite-voxel discretization under stronger dephasing at higher field strength.^95,96^

To examine the effects of the relaxometric constants on susceptibility source separation, the trends of *χ_para_* and *χ_dia_* were simulated over a wide range of *D_r_*_,*para*_ and *D_r_*_,*dia*_ values (Fig. 6; see Appendix A.3 for an analytical interpretation). Figs. 6a and 6d show the dependence of *χ_para_* and *χ_dia_*, respectively, on both relaxometric constants using three-dimensional surfaces. When *D_r_*_,*dia*_ was fixed at 90 Hz/ppm, both *χ_para_* and *χ_dia_* decreased as *D_r_*_,*para*_ increased across all ROIs (Figs. 6b and 6e). *χ_para_* remained positive across the explored *D_r_*_,*para*_ range. However, *χ_dia_* values in deep gray matter regions became negative at higher *D_r_*_,*para*_ values, which is biologically implausible. In particular, at the previously reported *D_r_*_,*para*_ of 114 Hz/ppm, *χ_dia_* in the globus pallidus was already negative (Fig. 6e). Moreover, increasing *D_r_*_,*para*_ altered the relative ordering of ROIs regarding *χ_dia_*. For example, at low *D_r_*_,*para*_, *χ_dia_* was lower in the caudate than in the globus pallidus, consistent with myelin differences observed in histology and MTsat (see Figs. 4 and 5). This relationship was reversed at higher *D_r_*_,*para*_ values, with *χ_dia_* becoming higher in the caudate than in the globus pallidus. Varying *D_r_*_,*dia*_ mainly affected the slopes of the *χ_para_* and *χ_dia_* trends, while preserving their overall characteristics. Figs. 6c and 6f demonstrate the dependence of *χ_para_* and *χ_dia_* on *D_r_*_,*dia*_ when *D_r_*_,*para*_ is fixed at 60 Hz/ppm. Both trends exhibited a monotonic decrease with increasing *D_r_*_,*dia*_, maintaining positive values and preserving the relative ordering across ROIs.

**Figure 5.**
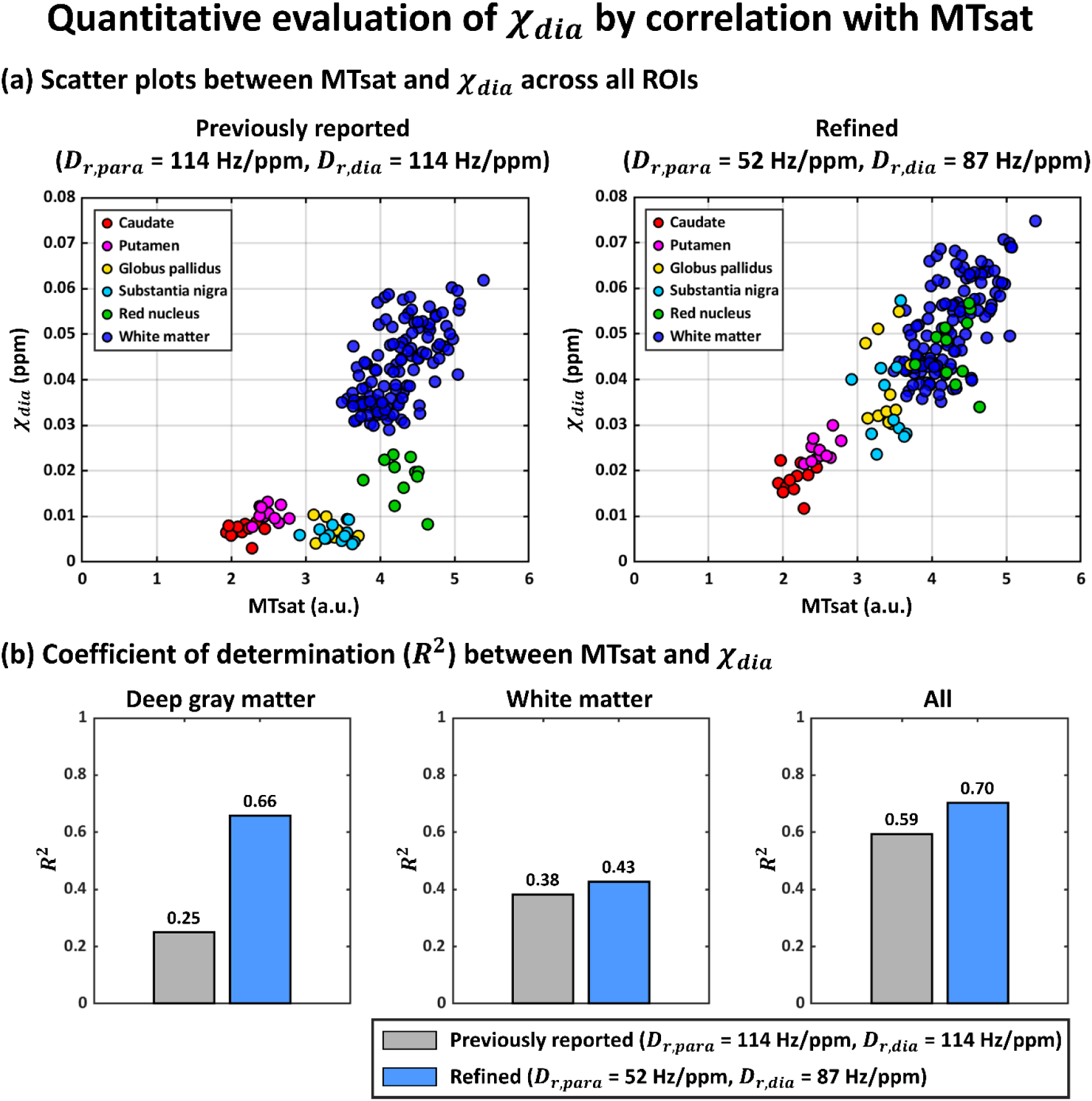
Quantitative evaluation of *χ_dia_* by correlation with MTsat in the SNU dataset at 3T. (a) Scatter plots and (b) the coefficients of determination (*R*^2^) between MTsat and *χ_dia_* reconstructed using previously reported constants (*D_r_*_,*para*_ = 114 Hz/ppm, *D_r_*_,*dia*_ = 114 Hz/ppm) and the refined constants (*D_r_*_,*para*_ = 52 Hz/ppm, *D_r_*_,*dia*_ = 87 Hz/ppm) are illustrated. The refined constants yield higher diamagnetic susceptibility values in deep gray matter regions, leading to improved correlation between MTsat and *χ_dia_*.

**Figure 6.**
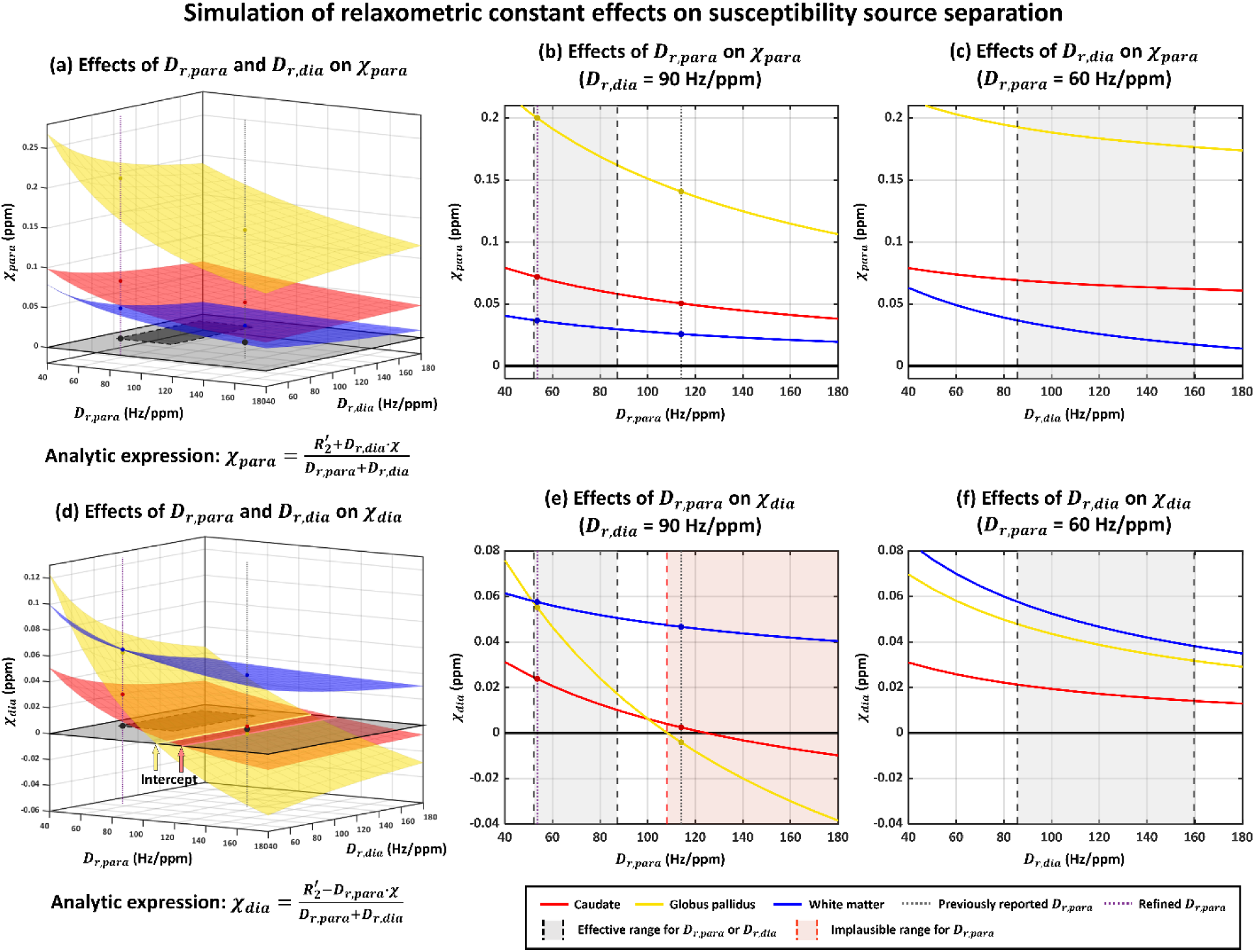
Numerical simulation of relaxometric constant effects on susceptibility source separation. (a, d) Group-averaged paramagnetic (*χ_para_*) and diamagnetic susceptibility (*χ_dia_*) values are shown as functions of *D_r_*_,*para*_ and *D_r_*_,*dia*_, each ranging from 40 to 180 Hz/ppm, for three representative regions of interest (ROIs). The effective relaxometric constant ranges are highlighted as gray-shaded regions, and the previously reported and refined constant pairs are marked with dotted lines. (b, e) When *D_r_*_,*dia*_ was fixed at 90 Hz/ppm, increasing *D_r_*_,*para*_ altered the relative ordering of *χ_dia_* across deep gray matter ROIs, even leading to negative values at higher *D_r_*_,*para*_ (red-shaded region in (e)). In contrast, *χ_para_* values remained positive across the explored range. (c, f) When *D_r_*_,*para*_ was fixed at 60 Hz/ppm, varying *D_r_*_,*dia*_ primarily modulated the magnitude of *χ_para_* and *χ_dia_*, while preserving their relative ordering across ROIs. The fixed values 90 and 60 Hz/ppm are the grid values closest to the mean estimate across the 3T datasets.

These simulation results highlight that accurate estimation of *D_r_*_,*para*_ is particularly important for obtaining plausible *χ_dia_* values in deep gray matter regions. The effect of *D_r_*_,*para*_ on *χ_para_* and the effects of *D_r_*_,*dia*_ on both susceptibility components mainly scale the absolute susceptibility estimates, while preserving the overall regional patterns. Group-averaged susceptibility source separation maps corresponding to this simulation are summarized in Fig. S4.

## 5. Discussion

In this study, the relaxometric constants for susceptibility source separation were refined by relaxing two biologically implausible assumptions underlying conventional source separation approaches.^1^ First, effective ranges of *D_r_*_,*para*_ and *D_r_*_,*dia*_ were empirically estimated by translating literature-based *post mortem* relationships between qMRI parameters and concentrations of iron and myelin to *in vivo* conditions. These estimations yielded distinct effective ranges, suggesting that the assumption of identical relaxometric constants for paramagnetic and diamagnetic sources may not be valid and that the previously used *D_r_*_,*para*_ value of 114 Hz/ppm^34,35^ may have been overestimated. Second, a new multivariate regression model was proposed to estimate *D_r_*_,*para*_ while explicitly accounting for the myelin contribution in deep gray matter regions, which was neglected in the conventional approaches. This model was evaluated using multiple datasets across different sites, magnetic field strengths, and myelin-sensitive quantitative MRI parameters. Across all datasets, the proposed regression yielded lower estimates for *D_r_*_,*para*_ than the conventional method. Notably, the refined *D_r_*_,*para*_ values fell within or within one standard error of the empirically defined effective range of *D_r_*_,*para*_, providing additional support for the validity of the proposed multivariate regression model. Reconstructing the susceptibility sources using the refined *D_r_*_,*para*_ yielded more biologically plausible *χ_dia_* maps, with improved correlation between *χ_dia_* and myelin-sensitive quantitative parameters.

The discrepancy between the previously reported and newly estimated *D_r_*_,*para*_ originates from two sources. The first is the regression method. Unlike the ordinary least squares regression used in previous studies, the weighted ODR used in this study accounts for measurement errors in both *R*_2_^′^ and *χ*. In addition, an intercept term was included to absorb offsets that are not explained by the proportional relationship between *R*_2_^′^ and *χ*, such as the QSM reference. With these modifications, the *D_r_*_,*para*_ values estimated using the conventional linear regression in this study were already lower than the previously reported value of 114 Hz/ppm across the 3T datasets (see Fig. 2b). The second source is related to the non-negligible contribution of myelin to magnetic susceptibility in deep gray matter regions such as the globus pallidus and red nucleus.^25,36^ As myelin contributes negatively to QSM but positively to *R*_2_^′^, neglecting its presence in these regions leads to an overestimation of *D_r_*_,*para*_ when using the conventional regression. Such overestimation drives the reconstructed *χ_dia_* values toward zero in deep gray matter regions, resulting in biologically implausibly low myelin estimates in the *χ_dia_* maps (see Figs. 4a, 4d, and 6e; Appendix A.3). The proposed multivariate regression explicitly accounts for myelin contribution in these regions by incorporating a myelin-sensitive qMRI parameter into the regression model, thereby yielding a further reduced *D_r_*_,*para*_ estimate.

Through those refinements, the newly estimated *D_r_*_,*para*_ values landed within the empirically derived effective ranges, unlike the previously reported value that exceeded the upper bound at 3T. The only exception was the MPI-CBS dataset, which showed a *D_r_*_,*para*_ value slightly below the lower bound but within one standard error of it. The coefficients of Stueber et al., on which the effective ranges were based, were estimated using ordinary least squares regression,^39^ which does not account for measurement errors in the iron and myelin concentrations. Additionally, the *post mortem* tissues were obtained from older donors than the young adult participants in this study. Age-related differences in tissue composition may alter the relationship between qMRI parameters and iron and myelin concentrations. These factors may have shifted the effective ranges toward higher values, and their impact should be further investigated.

For *χ_para_*, *D_r_*_,*para*_ mainly scales the absolute susceptibility estimates while preserving the overall spatial pattern (see Figs. 3 and 6b; Appendix A.3). The refined *D_r_*_,*para*_ yielded higher *χ_para_* than the previously reported constants (Table 1). Based on *post mortem* iron concentrations from the literature for the age range of the SNU dataset (mean age of 25.6 ± 3.1 years),^97^ the estimated iron concentrations are 196 ± 31 *μ*g/g for the globus pallidus and 39 ± 8 *μ*g/g for frontal white matter. Assuming that all iron is present in a ferritin-bound form, iron concentrations can be converted to bulk susceptibility using a ferritin-bound iron mass susceptibility of 1.24 ppm⋅m^3^/kg^98^ and a tissue density of 1.04 g/cm^3^. This conversion yields expected paramagnetic susceptibility values of 0.25 ± 0.04 ppm for the globus pallidus and 0.05 ± 0.01 ppm for frontal white matter. Although the *χ_para_* values obtained using the refined *D_r_*_,*para*_ remained approximately 30-45% lower than these literature-derived estimates (Table 1), they were closer than those obtained using the previously reported constants. This remaining difference should be interpreted with caution, given that the conversion from *post mortem* iron concentration to bulk susceptibility is inherently approximate.

The use of multiple datasets spanning several sites, different myelin-sensitive qMRI parameters, and two magnetic field strengths is an important aspect of this study, demonstrating the robustness of the main results. A key observation was that the proposed multivariate regression consistently reduced the estimated *D_r_*_,*para*_, despite differences in data acquisition and processing across datasets (Figs. 2b and S5). This consistency suggests that the reduction in *D_r_*_,*para*_ is robust against the dataset-specific acquisition and processing differences. However, these differences may have contributed to variability in the absolute *D_r_*_,*para*_ estimates. In particular, the CSU dataset exhibited an absolute *D_r_*_,*para*_ estimate about 20% higher than those of the other 3T datasets (Fig. 2b). Potential contributors include differences in shimming conditions across sites, which may induce region-specific variations in macroscopic field inhomogeneity,^99^ potentially biasing *R*_2_^∗^ and, consequently, *R*_2_^′^ estimations. In addition, unlike the SNU and MPI-CBS datasets, which were processed from k-space data, the CSU dataset was processed from vendor-reconstructed DICOM images. Vendor-specific image reconstruction steps, such as spatial filtering and coil combination (only partly openly documented), may influence quantitative parameter estimation.

The inclusion of both 3T and 7T datasets enabled an assessment of the field-strength dependence of *D_r_*_,*para*_, providing further insights into the biophysical mechanisms underlying iron-induced transverse relaxation. The estimated *D_r_*_,*para*_ at 7T was 3.7 ± 0.2 times greater than that obtained at 3T, exceeding the magnetic field strength ratio of 2.3. Together with the absolute values of the relaxometric constants, this super-linear field dependence suggests that the relaxation occurs in an intermediate regime between static dephasing and motional narrowing. In the static dephasing regime, *R*_2_^′^ scales linearly with magnetic field strength for a given tissue composition and inclusion geometry, providing an upper-limit estimate of *R*_2_^′^ and the relaxometric constant.^22^ In brain tissue, however, rapid diffusion causes water molecules to sample a distribution of local frequencies, partially averaging microscopic field perturbations.^26^ This process narrows the frequency distribution, and thereby reduces both *R*_2_^′^ and the relaxometric constant. In complete motional narrowing, where the local frequency distribution approaches a delta-like distribution, *R*_2_^′^ and the relaxometric constant approach zero.^26^ The *D_r_*_,*para*_ values estimated in this study were approximately 17% and 27% of the values predicted by static dephasing theory at 3T and 7T, respectively. This indicates that diffusion substantially influences the relaxation at both field strengths, but its relative contribution becomes less dominant at higher magnetic field strength.

The relaxation behavior can be conceptualized using a dimensionless parameter *λ*, which is defined as the product of the characteristic frequency (*δω*) and the diffusion correlation time (*τ_c_*).^27^ *δω* reflects the strength of susceptibility-induced local frequency perturbations, whereas *τ_c_* represents the time scale over which water molecules diffuse through these variations. A larger *λ* indicates that spins accumulate more phase before the local frequency perturbations are averaged out by diffusion, with the limiting case (*λ* ≫ 1) corresponding to the static dephasing regime. Various factors can influence *λ*, including magnetic field strength and tissue microstructure. Higher magnetic field strength increases the magnitude of local frequency perturbations, i.e., *δω*, raising the upper-limit of static dephasing.^22^ At the same time, it also increases *λ* for a given *τ_c_*, shifting the relaxation behavior toward the static dephasing regime.^26,100^ A relatively homogeneous distribution of tissue iron, on the other hand, would produce weaker spatial variation in local frequency, thereby reducing *δω* and *λ*.^26^ These factors may partly explain the mechanisms underlying the observed results at 3T and 7T and indicate that the physical interpretation of *R*_2_^′^ in the intermediate regime is more complex than the simplified linear relationship assumed in susceptibility source separation. In particular, *R*_2_^′^ is also not a well-defined parameter because it does not only depend on total content and shape of magnetic inclusions, but also on the diffusion coefficient and parameters of the acquisition sequence.^26,101^ Nevertheless, even in the intermediate regime, *R*_2_^′^ is expected to retain a monotonic dependence on the total content of magnetic inclusions^22,26^ and the empirical model underlying susceptibility source separation remains practically valid and useful. Consequently, an empirical relaxometric constant can still be defined to describe this relationship and provide a practical and robust framework for estimating tissue iron and myelin content.

Several issues remain to be addressed in future studies. The first concerns the choice of exact values for *D_r_*_,*dia*_. In this study, *D_r_*_,*dia*_ was fixed to the value estimated from the conventional linear regression, as the proposed approach cannot directly estimate *D_r_*_,*dia*_. This choice was supported by the fact that the selected value lies within the effective range of *D_r_*_,*dia*_. Furthermore, the simulation results provided additional support for this choice by showing that changes in *D_r_*_,*dia*_ largely preserved the overall patterns of susceptibility maps (see Figs. 6c, 6f, and S4). However, as varying *D_r_*_,*dia*_ can alter the absolute susceptibility values, determining an appropriate value for *D_r_*_,*dia*_ remains important for accurate susceptibility quantification. Notably, recently proposed advanced biophysical models integrate multi-compartmental myelin water imaging with susceptibility source separation, moving beyond a mono-exponential decay as described by *D_r_*_,*dia*_.^102–104^ These models represent distinct water compartments, such as intra-axonal, extra-axonal, and myelin water, using a multi-exponential signal model combined with iron-related paramagnetic contributions. Although these models provide more detailed biophysical descriptions and more interpretable parameter estimates, they require the simultaneous estimation of a larger number of parameters, making them more sensitive to noise and parameter uncertainty. Hybrid approaches that leverage advanced biophysical models to derive reliable estimation of *D_r_*_,*dia*_, which can then be incorporated into simpler and more practical susceptibility source separation frameworks, may represent an important direction for future research.

Second, the spatial invariance and inter-individual consistency of the relaxometric constants need to be further investigated.^4,38^ This study relaxed two assumptions that *D_r_*_,*para*_ and *D_r_*_,*dia*_ are identical, and that deep gray matter regions have negligible myelin contribution. However, it still assumed *D_r_*_,*para*_ and *D_r_*_,*dia*_ to be constant across brain regions and individuals. As discussed above, the relaxometric constants are determined by the microscopic distribution and geometry of susceptibility inclusions, which shape the spatial pattern of local frequency perturbations, as well as by water diffusion in tissue.^22,26^ Therefore, they may vary across brain regions, individuals, the lifespan, and pathological alterations. Future quantitative studies of the microstructure distribution of iron and myelin in the human brain can help determine how these factors influence the relaxometric constants.^28,30,105,106^ Such information further enables the proposed approach to be extended to account for these variations in the relaxometric constants.

This study broadens the applicability of the susceptibility source separation technique by enabling myelin mapping within deep gray matter. Conventional relaxometric constant estimation yielded near-zero *χ_dia_* values in several deep gray matter regions, limiting the ability to assess myelin distributions in these regions. The refined *D_r_*_,*para*_ enabled biologically plausible *χ_dia_* mapping across deep gray matter structures in which myelin is present. Compared with other myelin mapping techniques, such as magnetization transfer imaging and myelin water imaging,^107,108^ susceptibility source separation offers a relatively simple acquisition protocol using only GRE and SE measurements,^1,4^ or even GRE data alone.^2,35^ This flexibility also facilitates high-resolution imaging. In addition, the susceptibility source separation provides paramagnetic and diamagnetic susceptibility maps simultaneously, allowing iron– and myelin-related contributions to be assessed together. This may provide a basis for future applications investigating subcortical iron accumulation and myelin alterations in neurological disorders and aging.

## 6. Conclusions

In this study, we refined the relaxometric constants used in susceptibility source separation by addressing two biologically implausible assumptions underlying the conventional approach. First, effective ranges of *D_r_*_,*para*_ and *D_r_*_,*dia*_ are empirically established independently, without assuming that they are equal. Second, a multivariate regression framework is introduced to estimate *D_r_*_,*para*_, which explicitly accounts for myelin contributions using myelin-sensitive qMRI parameters. Across multiple sites and magnetic field strengths, the proposed framework consistently yielded lower *D_r_*_,*para*_ values than the conventional approach. Importantly, the refined approach produced biologically plausible *χ_dia_* maps, particularly in deep gray matter regions. These methodological advances extend the applicability of susceptibility source separation to the assessment of subcortical myelin. This may facilitate future investigations of demyelination in clinical populations, including patients with neurodegenerative disorders, in which deep gray matter structures are frequently affected.

## Appendix

### **A.1** Calculation of effective relaxometric constant ranges

To define the effective ranges in section 2.1, literature-based estimates of the relaxometric constants were derived by combining the empirical coefficients *a_Fe_*, *a_Myl_*, *b_Fe_*, and *b_Myl_* reported by Stueber et al.^39^ with the scaling factors *α*, *β*, and *γ*, following Eqs. 9 and 10. Let *σ_aFe_*, *σ_aMyl_*, *σ_bFe_*, *σ_bMyl_*, *σ_α_*, *σ_β_*, and *σ_γ_* denote the standard errors of these coefficients and scaling factors, respectively. Assuming that these errors are independent, the standard errors of *D_r_*_,*para*_ and *D_r_*_,*dia*_ can be expressed using first-order error propagation:

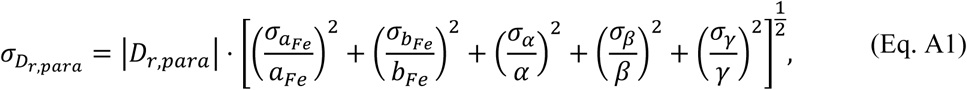

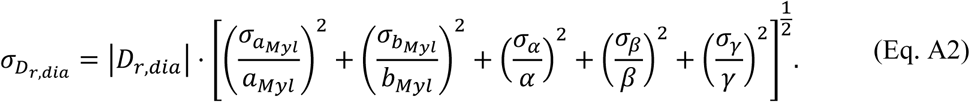

The effective ranges of the relaxometric constants were then defined as the corresponding 95% confidence intervals under the assumption of a normal distribution: [*D_r_*_,*para*_ − 1.96 ⋅ *σ_Dr_*_,*para*_, *D_r_*_,*para*_ + 1.96 ⋅ *σ_Dr_*_,*para*_] and [*D_r_*_,*dia*_ − 1.96 ⋅ *σ_Dr_*_,*dia*_, *D_r_*_,*dia*_+ 1.96 ⋅ *σ_Dr_*_,*dia*_].

### A.2 Orthogonal distance regression for *D_r_*_,*para*_ estimation

Orthogonal distance regression (ODR) is a regression method that accounts for errors in all variables.^109,110^ It estimates the regression coefficients by minimizing the sum of squared errors across all variables, under the constraint that the error-corrected data points satisfy the model. For the proposed model (Eq. 12), each measured variable of the *i*-th data point (subject-wise ROI mean) is expressed as the sum of its true value and an error term *δ*:

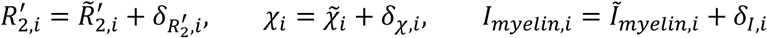

where the true values, denoted by tildes, satisfy *R̃*^′^_2,*i*_ = *D_r_*_,*para*_ ⋅ *χ̃_i_* + *c*_1_ ⋅ *Ĩ_myelin_*_,*i*_ + *c*_2_, with *c*_1_ and *c*_2_ denoting the remaining coefficients of Eq. 12. Since *R*^′^_2_, *χ*, and *I_myelin_* have different units, the errors are normalized by their SDs, *σ*_*R*′2_, *σ_χ_*, and *σ_I_*, respectively. Assuming that those measurement errors are independent, the coefficients can be estimated by minimizing the sum of the normalized squared errors subject to the model:

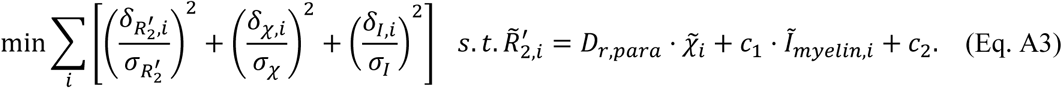

By eliminating the errors for each data point using a Lagrange multiplier, Eq. A3 is equivalent to

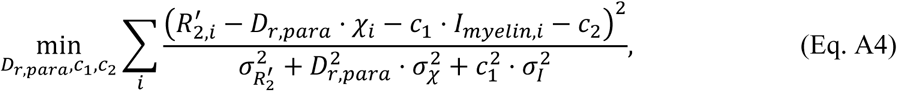

which corresponds to the sum of squared orthogonal distances between the data points and the fitted model in the space scaled by the error SDs. *D_r_*_,*para*_, *c*_1_, and *c*_2_ are estimated by solving Eq. A4. Similarly, for the conventional model (*R*_2_^′^ = *D_r_*_,*para*_ ⋅ *χ* + *c*), the coefficients are estimated by

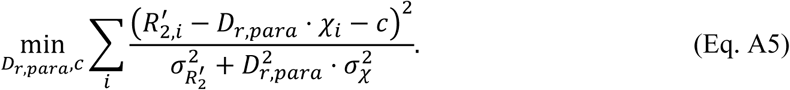

In this study, the error SDs used for weighting were obtained from test-retest SDs of the ROI means (see Table S2).

### **A.3** Analytical interpretation of relaxometric constant effects on susceptibility source separation

By analytically solving Eqs. 1 and 2, *χ_para_* and *χ_dia_* are expressed as:

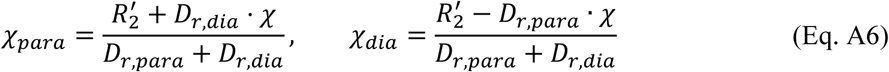

Both constants appear in the common denominator, which scales both components without changing their sign or regional ordering. In addition, *D_r_*_,*para*_ appears in the numerator of *χ_dia_*, and *D_r_*_,*dia*_ in that of *χ_para_*. Increasing *D_r_*_,*para*_ reduces *χ_dia_* in regions with positive *χ*, potentially to negative values. This relation can alter the ROI ordering through regional differences in *R*_2_^′^ and *χ* (e.g., caudate and globus pallidus; Fig. 6e). Likewise, increasing *D_r_*_,*dia*_ could lead to negative *χ_para_* in regions with negative *χ*, such as white matter, although this was not observed within the explored range (Fig. 6c).

## Data and Code Availability

The data used in this study are available on request. The data can only be shared following Institutional Review Board (IRB) approval due to data protection and ethical restrictions. The code for the multivariate regression is publicly available at the following GitHub repository: https://github.com/sakkar2/Refining_Relaxometric_Constant_in_Susceptibility_Source_Separation/releases/tag/v1.0

## Author Contributions

**TK:** Conceptualization, Data curation, Formal analysis, Investigation, Methodology, Software, Validation, Visualization, Writing – original draft, review, and editing.

**NK:** Conceptualization, Data curation, Formal analysis, Investigation, Methodology, Software, Validation, Visualization, Writing – original draft, review, and editing.

**SF:** Data curation, Formal analysis, Investigation, Methodology, Software, Writing – review and editing

**AB:** Formal analysis, Funding acquisition, Investigation, Methodology, Project administration, Resources, Supervision, Writing – review and editing.

**KP:** Investigation, Methodology, Software, Writing – review and editing.

**PB:** Investigation, Software, Methodology, Formal analysis, Writing – review and editing

**MZ:** Data curation, Formal analysis, Investigation, Methodology, Writing – review and editing

**PT:** Investigation, Writing – review and editing

**AG:** Investigation, Writing – review and editing

**GV:** Funding acquisition, Supervision, Writing – review and editing

**GG:** Validation, Writing – review and editing

**VE:** Validation, Writing – review and editing

**SH:** Validation, Writing – review and editing

**NW:** Conceptualization, Funding acquisition, Methodology, Project administration, Resources, Software, Supervision, Writing – review and editing

**JL:** Conceptualization, Funding acquisition, Methodology, Project administration, Resources, Supervision, Writing – original draft, review, and editing

**EK:** Conceptualization, Data curation, Funding acquisition, Methodology, Project administration, Resources, Supervision, Validation, Writing – original draft, review, and editing

## Acknowledgements

This work was supported by the National Research Foundation of Korea (NRF), Korea Basic Science Institute, and Institute of Information & communication Technology Planning & Evaluation (IITP) under the artificial intelligence semiconductor support program to nurture the best talents grant funded by the Korea government (MSIT) and the Ministry of Education (RS-2024-00349509, RS-2024-00438392, RS-2024-00435727, IITP-2026-RS-2023-00256081). This work also received funding from the German Research Foundation (DFG) within the project eBer-25-66796. This work was further supported under the aegis of the EU Joint Programme – Neurodegenerative Disease Research (JPND; https://neurodegenerationresearch.eu), with funding from the Federal Ministry of Research, Technology and Space (BMFTR; grant number 01ED2508) and the Fonds National de la Recherche Scientifique (FRS-FNRS) through the IRONSLEEP/HISTOPARK and SCAIFIELD projects (PINT-MULTI R.8011.21, R.8002.25, and R.8006.20). Additional support was provided by the FRS-FNRS (T.0242.19, T.0238.23, and J.0222.20), Fondation Recherche Alzheimer (SAO-FRA 2022/0014), Fondation Léon Frédéricq, ULiège, and the European Regional Development Fund (Biomed-Hub, WALBIOIMAGING).

The ULiège dataset was collected at the GIGA-In Vivo Imaging platform of ULiège, Belgium. The data collected at Colorado State University was supported by AARG-NTF-21–849265 from the Alzheimer’s Association and 1R21AG068939–01A1 from the National Institute on Aging.

PT, AG, and GV are supported by the FRS-FNRS (Belgium). MZ is supported by SAO-FRA and Siemens Healthcare. NK is supported by the International Max Planck Research School on Cognitive NeuroImaging.

