## Supplementary Information for "Refining the relaxometric constant in susceptibility source separation"

### Table of contents



#### Supplementary methods

- Weights for orthogonal distance regression
- Scaling factors for empirical derivation of effective relaxometric constant ranges
- Estimation of $D_{r,para}$ using R2PRIMEnet-derived $R_2'$

#### Supplementary figures and tables

- Figure S1 ~ S5.
- Table S1 ~ S4.

### Supplementary methods

#### *Weights for orthogonal distance regression*

In this study, orthogonal distance regression (ODR) was used to estimate $D_{r,para}$ from Eq. 12 of the main manuscript. To perform this regression, the error standard deviation (SD) of each variable (i.e., $R_2'$, $\chi$, and $I_{myelin}$) is required as its weight. Since each data point in the regression is a subject-wise region of interest (ROI) mean, these SDs should describe the error of a single ROI mean. Therefore, the error SDs were obtained as the test-retest SDs of ROI means to capture the variation of each ROI mean across repeated scans of the same participants.[110] For each variable *m*, the test-retest SD was calculated as the within-subject SD of ROI means across sessions, pooled over participants and ROIs:

$$\sigma_m = \left( \frac{\sum_s \sum_r \sum_{k=1}^{n_{s,r}} \left( m_{s,r,k} - \overline{m}_{s,r} \right)^2}{\sum_s \sum_r \left( n_{s,r} - 1 \right)} \right)^{1/2}. \qquad \text{(Eq. S1)}$$

where $m_{s,r,k}$ is the ROI mean of variable *m* in ROI *r* of participant *s* in session *k*, and $\underline{m}_{s,r}$ is its average over the $n_{s,r}$ sessions. The numerator is the sum of squared deviations of each ROI mean from its session average, and the denominator is the total number of degrees of freedom of the repeated measurements.

The test-retest SDs were estimated from traveling-heads data acquired as a pilot study in the HISTOPARK project (https://www.cbs.mpg.de/neurophysics/third-party-funding/histopark). The data were acquired using the same multi-parameter mapping (MPM) protocols as the MPI-CBS and ULiege datasets, on scanners of the same type at multiple sites (3T: Prisma; 7T: Terra, Siemens Healthineers, Erlangen, Germany). At 3T, four participants were scanned in six, two, two, and four sessions (14 sessions in total), and at 7T, two participants were scanned in two and three sessions (five sessions in total). $R_2'$, quantitative susceptibility mapping (QSM), and magnetization transfer saturation (MTsat) maps were reconstructed and ROI means were computed in the same way as for the MPI-CBS and ULiege datasets (see Section 3.2 of the main manuscript). The weights of the MPI-CBS and ULiege datasets were calculated by Eq. S1 over the ROIs included in their respective regressions. However, since phase data were not available for the 3T sessions, the weight of $\chi$ for the MPI-CBS dataset (i.e., $\sigma_\chi$) was obtained from the QSM maps of the 7T sessions.

Since no corresponding test-retest data were available for the SNU and CSU datasets, the weights of $R_2'$ and $\chi$ (i.e., $\sigma_{R_2'}$ and $\sigma_\chi$) were assumed to be equal to those in the MPI-CBS data. The myelin-sensitive parameters, MTsat for SNU and the macromolecular pool size ratio for CSU, differ in scale from MTsat of the MPI-CBS dataset. Each was therefore assumed to be linearly related to MPI-CBS MTsat, with the slope $a$ estimated by ordinary least squares regression of the group-mean ROI values over the common ROIs

($a_{\text{SNU}}$ = 2.43; $a_{\text{CSU}}$ = 0.106). $\sigma_I$ of the SNU and CSU datasets was then obtained by multiplying $\sigma_I$ of the MPI-CBS dataset by $|a|$. The weights of all datasets are summarized in Table S2.

#### ***Scaling factors for empirical derivation of effective relaxometric constant ranges***

Three scaling factors, $\alpha$, $\beta$, and $\gamma$, were introduced to derive the effective ranges of the relaxometric constants from the empirical linear relationships in Eqs. 5, 6, and 7 of the main manuscript. They describe the differences in $R_2^*$ between 7T and 3T under *post mortem* conditions, between *post mortem* and *in vivo* conditions at 3T, and between $R_2^*$ and $R_2'$ under *in vivo* conditions at 3T, respectively. Each scaling factor was estimated separately for deep gray matter (DGM) and white matter (WM). The resulting values were then used to derive the effective ranges of $D_{r,para}$ and $D_{r,dia}$. The estimated scaling factors and their standard errors are summarized in Table S3.

##### *Scaling factor for field strength translation* ($\alpha$)

To estimate $\alpha$, a previously published *post mortem* qMRI dataset of a single human brain, acquired at both 3T and 7T, was used.[110] The 7T $R_2^*$ map was nonlinearly co-registered to the 3T $R_2^*$ map, and $\chi$-separation atlas-based labels were also transformed into the 3T $R_2^*$ space. Both registration procedures were performed using Advanced Normalization Tools (ANTs).[110] The scaling factor $\alpha$ and its standard error were estimated by fitting Eq. 5 of the main manuscript to the paired 7T and 3T $R_2^*$ measurement within the predefined DGM and WM ROIs using ODR. Given that both variables are $R_2^*$ values with the same unit, equal weights were assigned to them (i.e., $\sigma_{R_2^*,3\text{T}} = \sigma_{R_2^*,7\text{T}} = 1$). Since the dataset consisted of a single brain, voxel-wise rather than ROI-averaged measurements were used for regression to improve fitting stability.

##### *Scaling factor for post mortem to in vivo translation* ($\beta$)

Since paired *post mortem* and *in vivo* $R_2^*$ measurements from the same individual were unavailable, $\beta$ was estimated by comparing the 3T *post mortem* $R_2^*$ map used for $\alpha$ estimation with an *in vivo* 3T $R_2^*$ template. This template was constructed using the SNU dataset. For this, each subject’s MPRAGE image was registered to $R_2^*$ and then nonlinearly registered to the T1-weighted template of the $\chi$-separation atlas, which was resampled to 0.8 mm isotropic resolution to match that of the *post mortem* data. The resulting transformations were applied to the corresponding $R_2^*$ maps, which were then averaged across subjects. The *post mortem* $R_2^*$ map was also nonlinearly registered to the same template space. All registrations were performed using ANTs. As in the estimation of $\alpha$, $\beta$ and its standard error were estimated using ODR on the spatially corresponding voxel values within the predefined DGM and WM ROIs, with equal weights. For the derivation of effective ranges at 7T, an additional scaling factor, $\beta_{7\mathrm{T}}$, was estimated in the same way using the 7T *post mortem* $R_2^*$ map and 7T *in vivo* $R_2^*$ template created from the ULiege dataset.

At both field strengths, the WM-derived $\beta$ exhibited weak linear correlations, due to the relatively narrow range of $R_2^*$ values in WM (see Table S3). Given this limited linear correspondence, the WM-derived estimates were not used in the subsequent effective range calculation. Instead, the DGM-derived estimates were applied to WM. This represents a limitation of the currently available data, and further analyses of paired *in vivo* and *post mortem* MRI datasets are needed to obtain more reliable WM-specific scaling factors.

##### *Scaling factor for $R_2^*$ to $R_2'$ translation* ($\gamma$)

The scaling factor $\gamma$ and its standard error were estimated using ODR on paired *in vivo* 3T $R_2^*$ and $R_2'$ measurements of the SNU dataset, with equal weights. As measurements were available from multiple participants, subject-wise ROI means were used for regression, unlike the voxel-wise regressions for $\alpha$ and $\beta$. For the derivation of effective ranges at 7T, an additional scaling factor, $\gamma_{7\mathrm{T}}$, was estimated in the same way using the ULiege dataset.

#### ***Estimation of $D_{r,para}$ using R2PRIMEnet-derived $R_2'$***

To examine whether the estimation of $D_{r,para}$ is affected by the method used to generate $R_2'$, $D_{r,para}$ was additionally estimated using both the conventional linear regression and the proposed multivariate regression with R2PRIMEnet-derived $R_2'$ maps in the SNU, MPI-CBS, and ULiege datasets (Fig. S5). The weighted ODR was performed using the weights of each dataset reported in Table S2. Since R2PRIMEnet generates $R_2'$ maps in the 3T value range from both 3T and 7T $R_2^*$ inputs,[110] the $D_{r,para}$ estimate for the ULiege dataset was also interpreted within the 3T range. Accordingly, the weight of $R_2'$ ($\sigma_{R_2'}$) for the ULiege dataset was scaled to the 3T range by multiplying it by the slope of an ordinary least squares regression between the group-mean ROI values of the R2PRIMEnet-derived and 7T $R_2'$ (0.317), resulting in $\sigma_{R_2',\mathrm{ULiege}}$ = 0.431 Hz.

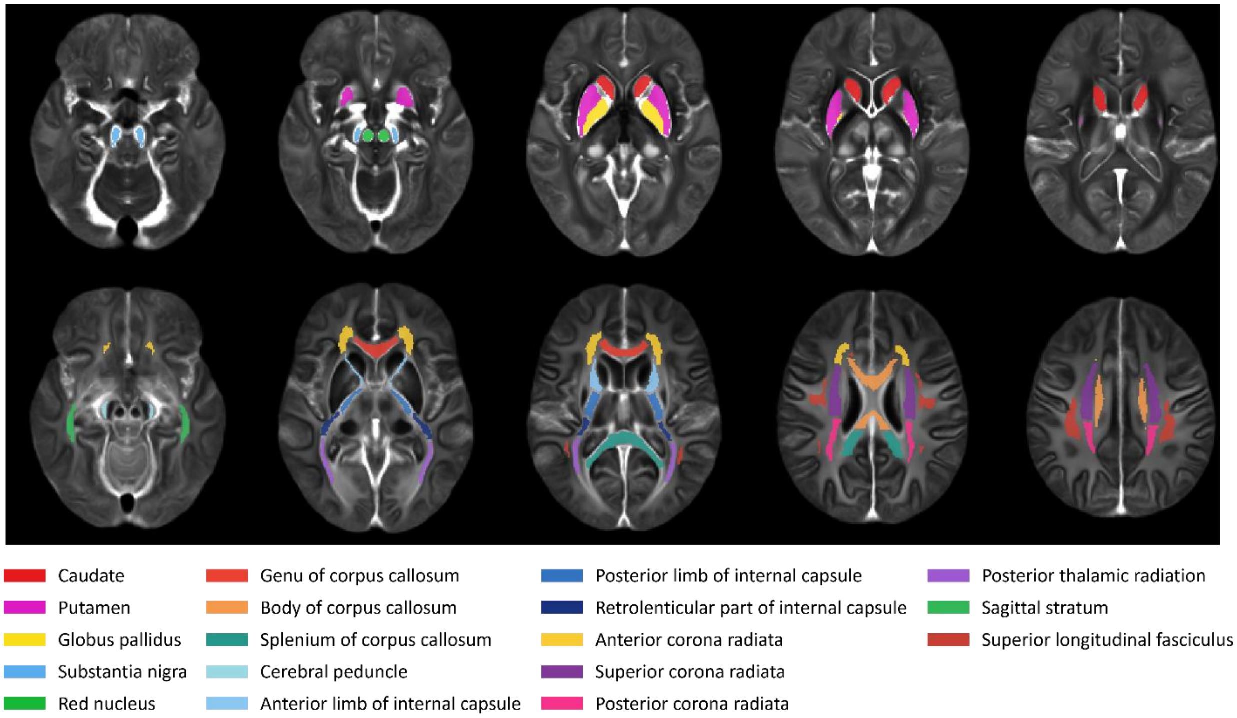


**Figure S1.** Region-of-interest labels overlaid on the $\chi$-separation template.

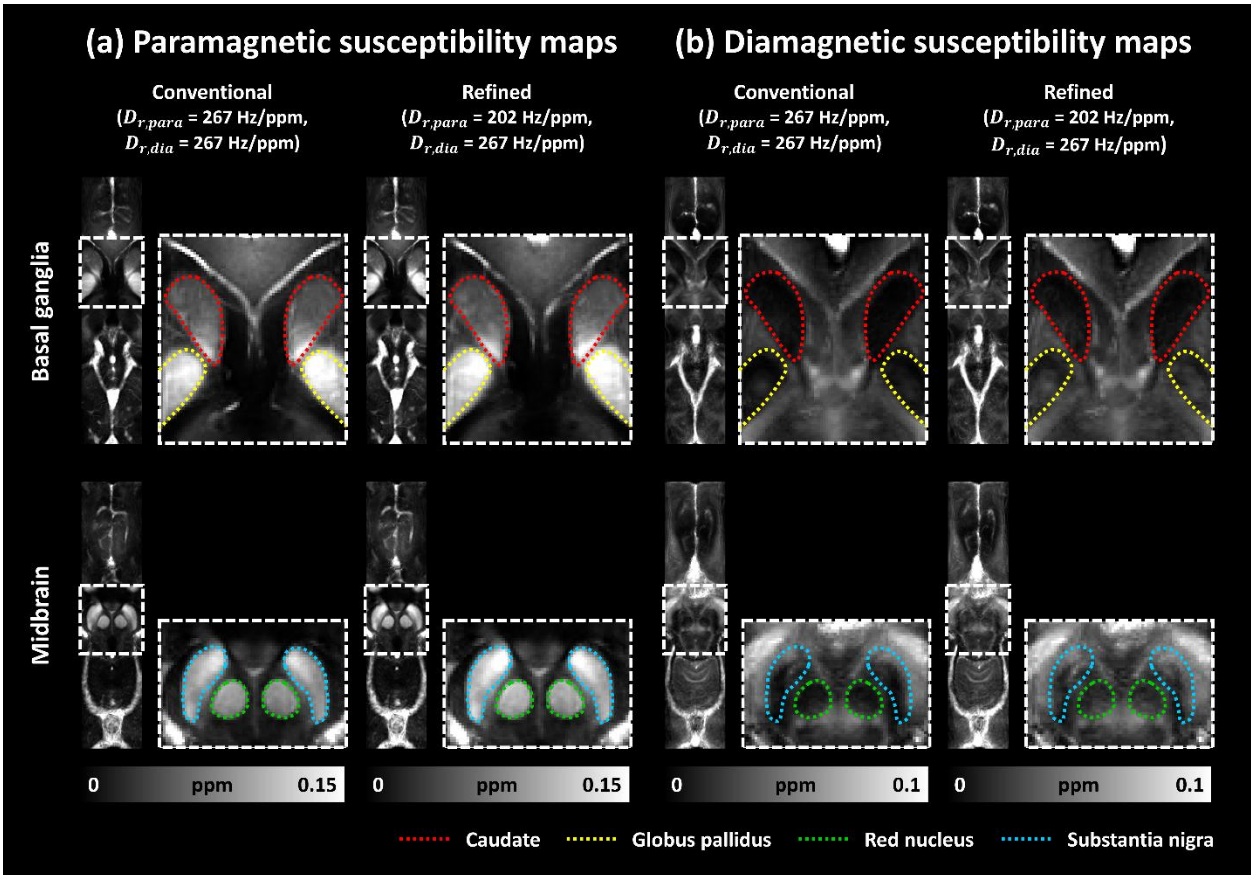


**Figure S2**. Comparison of (a) $\chi_{para}$ and (b) $\chi_{dia}$ maps reconstructed using the conventional ($D_{r,para}$ = 267 Hz/ppm, $D_{r,dia}$= 267 Hz/ppm; left columns) and refined ($D_{r,para}$ = 202 Hz/ppm, $D_{r,dia}$= 267 Hz/ppm; right columns) relaxometric constants in the ULiege dataset (7T). Group-averaged $\chi_{para}$ and $\chi_{dia}$ are shown for the basal ganglia and midbrain regions. The basal ganglia are partially truncated due to the slab-limited coverage. Both $\chi_{para}$ maps exhibit similar iron-rich structure patterns, while higher paramagnetic susceptibility values are observed when using the refined $D_{r,para}$. In contrast, the $\chi_{dia}$ map reconstructed using the refined $D_{r,para}$ demonstrates more plausible contrast within deep gray matter regions, whereas the $\chi_{dia}$ map reconstructed using the conventional $D_{r,para}$ shows values close to zero in these regions. This trend is consistent with the observations in the 3T dataset, despite the underestimation of susceptibility associated with slab-limited coverage.

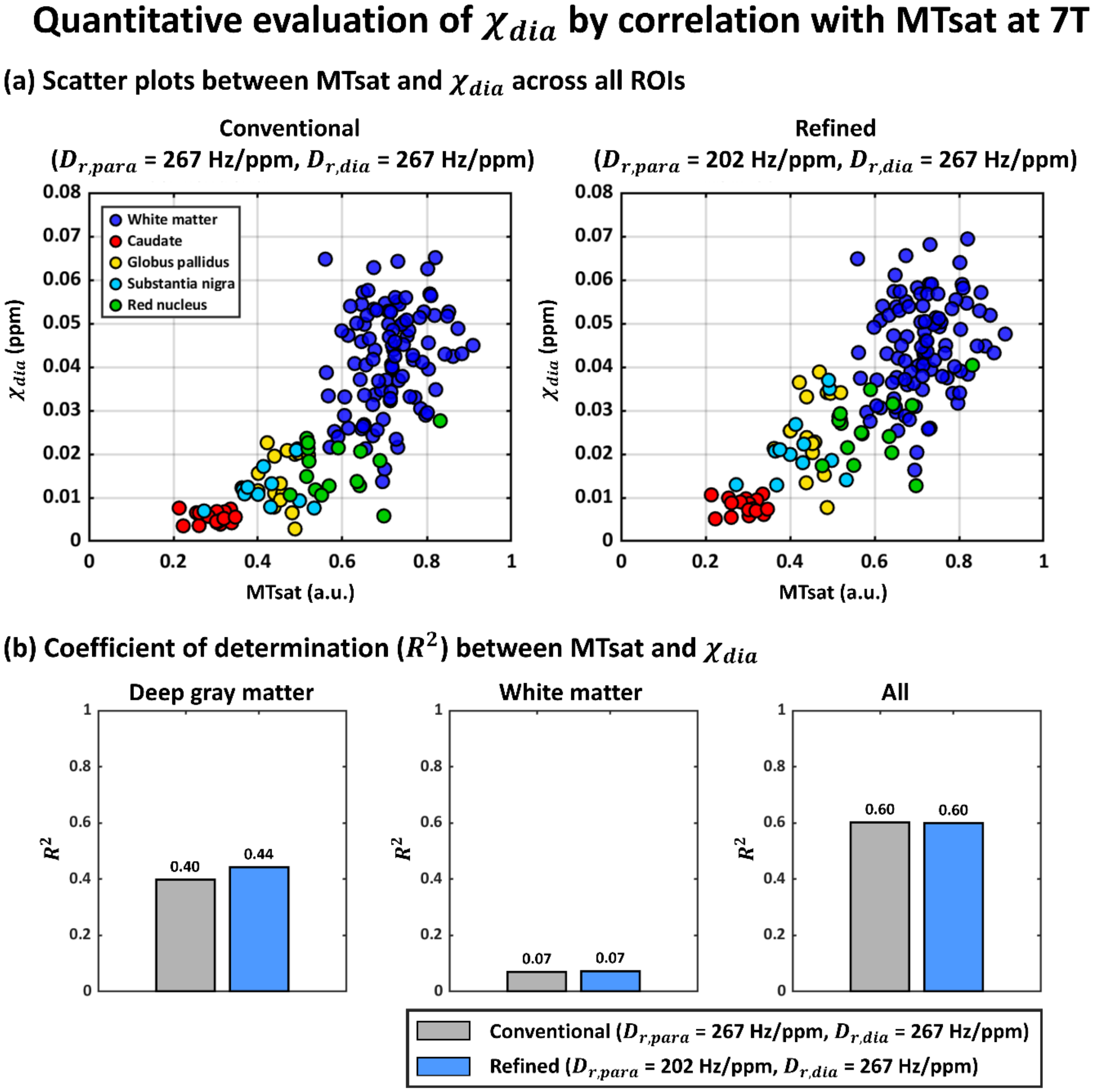


**Figure S3**. Quantitative comparison between MTsat and $\chi_{dia}$ in the ULiege dataset (7T). (a) Scatter plots and (b) coefficients of determination ($R^2$) between MTsat and $\chi_{dia}$ reconstructed using the conventional and refined relaxometric constants are illustrated. The refined constants yield higher diamagnetic susceptibility values in deep gray matter (DGM) regions. This leads to an improved correlation between MTsat and $\chi_{dia}$ in DGM. The correlations in white matter and across all ROIs remained comparable.

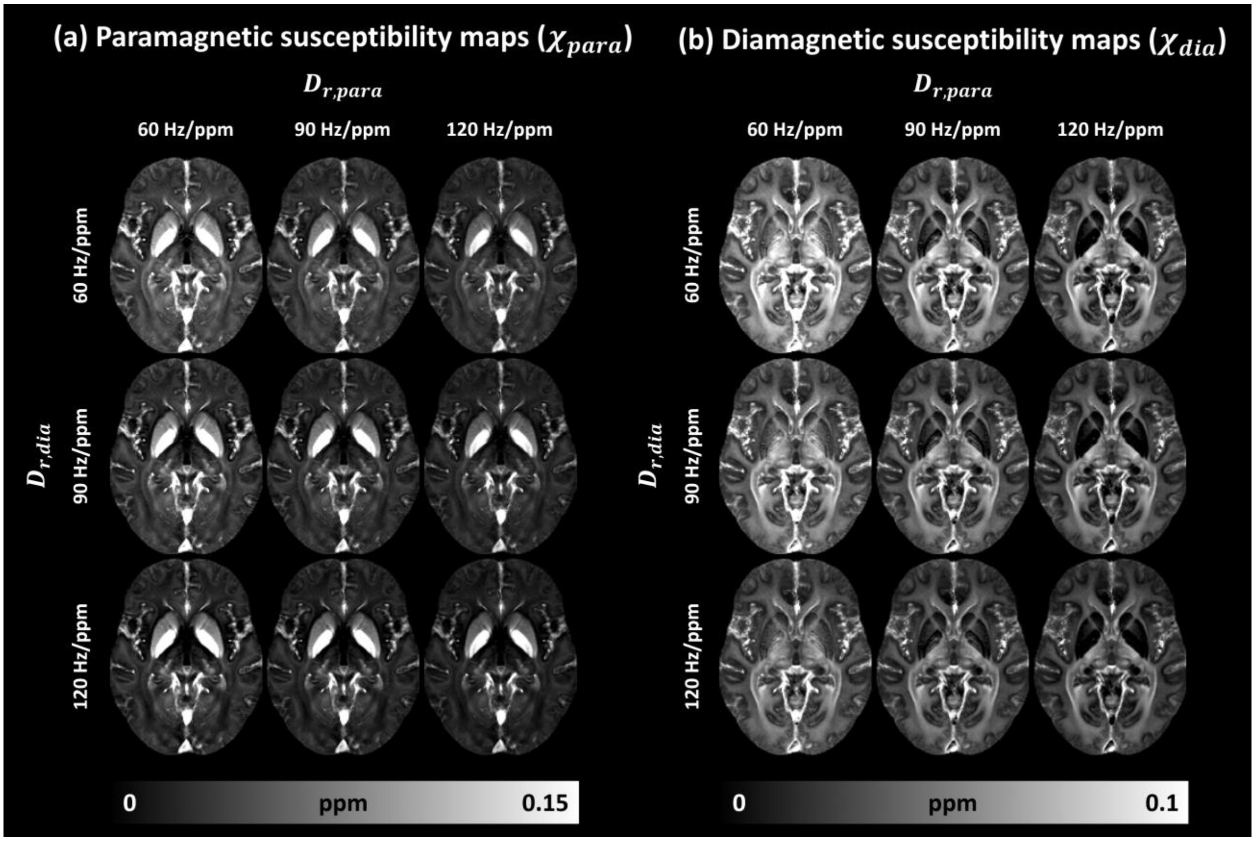


**Figure S4**. Group-averaged (a) paramagnetic and (b) diamagnetic susceptibility maps reconstructed across different combinations of $D_{r,para}$ and $D_{r,dia}$ values using the SNU dataset (3T). Increasing $D_{r,para}$ substantially alters $\chi_{dia}$ contrast in deep gray matter regions, whereas changes in $D_{r,dia}$ mainly scale the susceptibility values while preserving the overall spatial contrast.

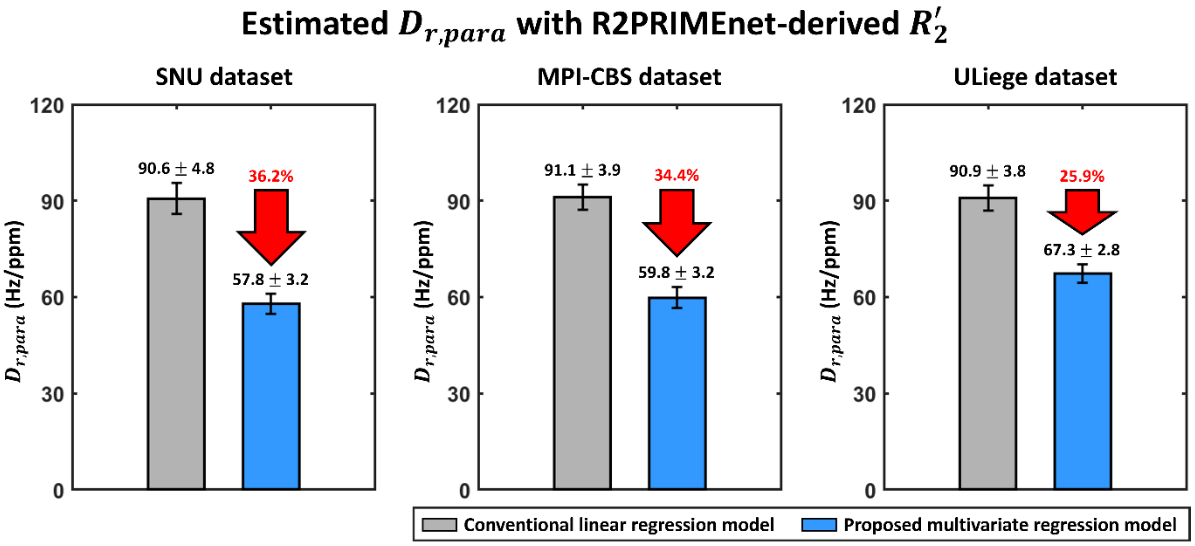


**Figure S5**. Estimation of $D_{r,para}$ using R2PRIMEnet-derived $R_2'$ maps in the SNU, MPI-CBS, and ULiege datasets. The proposed multivariate regression consistently yields lower $D_{r,para}$ estimates than the conventional linear regression, with reductions of 26-36%, comparable to those obtained using $R_2'$ derived from measured $R_2^{⬚}$ (Fig. 2 in the main manuscript). Since R2PRIMEnet generates $R_2'$ maps in the 3T range from either 3T or 7T $R_2^*$ inputs, the $D_{r,para}$ value for the ULiege dataset is also estimated within the 3T range.

**Table S1**. Summary of the MRI acquisition parameters for the four datasets: SNU, MPI-CBS, CSU, and ULiege datasets

| SNU dataset | | Multi-echo GRE | | Multi-echo SE | | MPRAGE | | MPM | | | |
|---|---|---|---|---|---|---|---|---|---|---|---|
| | | # 1 | # 2 | # 1 | # 2 | # 1 | # 2 | PDw | T1w | MTw | TFL |
| | TR (ms) | 38 | | 7600 | 10000 | 2400 | 2000 | 31 | | | 8190 |
| | TE (ms) | 7.7:5.03:32.85 | 6.7:5.23:32.85 | 15:15:90 | | 2.12 | 1.99 | 2.89:2.34:19.27 | | 2.89:2.34:9.91 | 1.97 |
| | Flip angle (°) | 15 | | 90 / 180 | | 8 | | 7 | 21 | 7 | 8 |
| | Voxel size ($mm^3$) | 1.0 × 1.0 × 1.0 | | 1.0 × 1.0 × 2.0 | | 1.0 × 1.0 × 1.0 | | 1.0 × 1.0 × 1.0 | | | 4.1 × 4.1 × 5.1 |
| | MT pulse | - | | - | | - | | - | - | Vendor MTC | - |
| | Number of subjects | 12 | 6 | 12 | 6 | 12 | 6 | 12 | | | |
| | MR system | Tim Trio | Cima.X | Tim Trio | Cima.X | Tim Trio | Cima.X | Cima.X | | | |

| MPI-CBS dataset | | MPM | | | | Multi-echo SE | MPRAGE |
|---|---|---|---|---|---|---|---|
| | | PDw | T1w | MTw | AFI | | |
| | TR (ms) | 24.5 | | | 50 / 150 | 7000 | 2300 |
| | TE (ms) | 2.3:2.32:18.54 | | 2.3:2.32:13.9 | 2.84 | 11:11:110 | 2.98 |
| | Flip angle (°) | 6 | 21 | 6 | 60 | 90 / 180 | 9 |
| | Voxel size ($mm^3$) | 0.8 × 0.8 × 0.8 | | | 4.0 × 4.0 × 4.0 | 0.8 × 0.8 × 0.8 | 1.0 × 1.0 × 1.0 |
| | MT pulse | - | - | Flip angle (°): 220<br>Duration (ms): 4<br>Offset (Hz): 2000 | - | - | - |
| | Number of subjects | 15 | 15 | 15 | 15 | 15 | 15 |
| | MR system | Prisma | | | | | |

| CSU dataset | | Multi-echo GRE | MPRAGE | Quantitative MT | | |
|---|---|---|---|---|---|---|
| | | | | EP-vfMT | MP2RAGE | TFL |
| | TR (ms) | 34 | 2300 | 35 | 4000 | 17150 |
| | TE (ms) | 4:5.11:29.55 | 2.32 | 7.8 | 3.16 | 2.12 |
| | Flip angle (°) | 14 | 8 | 15 | 4 / 5 | 8 |
| | Voxel size ($mm^3$) | 1.0 × 1.0 × 1.0 | 0.9 × 0.9 × 0.9 | 1.5 × 1.5 × 4.0 | 1.5 × 1.5 × 4.0 | 1.6 × 1.6 × 3.5 |
| | MT pulse | - | - | Flip angle (°): 0, 212, 434, 843<br>Offset (Hz): 1000, 2500, 3500, 5000, 7500, 15000 | - | - |
| | Number of subjects | 22 | 22 | 22 | 22 | 22 |
| | MR system | Skyra | | | | |

| ULiege dataset | | MPM | | | | Multi-echo SE | MP2RAGE |
|---|---|---|---|---|---|---|---|
| | | PDw | T1w | MTw | AFI | | |
| | TR (ms) | 22.4 | | | 25 / 125 | 6880 | 4300 |
| | TE (ms) | 3:2.52:15.6 | | 3:2.52:10.56 | 2.13 (sTx) / 3.30 (pTx) | 9.2:9.2:55.2 | 1.98 |
| | Flip angle (°) | 7 | 22 | 7 | 55 | 90 / 140 | 5 / 6 |
| | Voxel size ($mm^3$) | 0.6 × 0.6 × 0.6 | | | 4.0 × 4.0 × 4.0 | 0.6 × 0.6 × 0.6 | 0.75 × 0.75 × 0.75 |
| | MT pulse | - | - | Flip angle (°): 130<br>Duration (ms): 4<br>Offset (Hz): 3000 | - | - | - |
| | Number of subjects | 25 | 25 | 25 | 25 | 25 | 25 |
| | MR system | Terra | | | | | |

**Table S2.** Weights used in the orthogonal distance regression for each dataset.

| | Weights | | |
|---|---|---|---|
| | $\sigma_{R_2'}$ (Hz) | $\sigma_{\chi}$ (ppm) | $\sigma_I$ (a.u.) |
| SNU | 0.974 | 0.00670 | 0.112 |
| MPI-CBS | 0.974 | 0.00670 | 0.0462 |
| CSU | 0.974 | 0.00670 | 0.00487 |
| ULiege | 1.36 | 0.00701 | 0.0539 |

**Table S3.** Estimated scaling factors for the empirical derivation of effective relaxometric constant ranges. Estimated values, standard errors, and correlation coefficients for $\alpha$, $\beta$, and $\gamma$ in deep gray matter (DGM) and white matter (WM) are summarized. The WM-derived estimates of $\beta$ were not used in the effective range calculation due to weak correlation; the DGM-derived estimates of $\beta$ were applied to WM instead.

| $R_{2,post\ mortem,7T}^{*} \rightarrow R_{2,post\ mortem,3T}^{*}$ | | | | | | |
|---|---|---|---|---|---|---|
| | DGM | | | WM | | |
| | $\alpha$ | Standard error | Correlation coefficient | $\alpha$ | Standard error | Correlation coefficient |
| - | 0.354 | 0.008 | 0.848 | 0.411 | 0.025 | 0.692 |
| $R_{2,post\ mortem}^{*} \rightarrow R_{2,in\ vivo}^{*}$ | | | | | | |
| | DGM | | | WM | | |
| | $\beta$ | Standard error | Correlation coefficient | $\beta$ | Standard error | Correlation coefficient |
| 3T | 0.734 | 0.090 | 0.436 | 0.918 | 0.139 | 0.164 |
| 7T | 0.707 | 0.078 | 0.449 | 2.788 | 0.895 | 0.180 |
| $R_{2,in\ vivo}^{*} \rightarrow R_{2,in\ vivo}'$ | | | | | | |
| | DGM | | | WM | | |
| | $\gamma$ | Standard error | Correlation coefficient | $\gamma$ | Standard error | Correlation coefficient |
| 3T | 0.725 | 0.009 | 0.960 | 0.723 | 0.047 | 0.632 |
| 7T | 0.657 | 0.044 | 0.874 | 0.876 | 0.145 | 0.695 |

**Table S4**. Mean susceptibility values of $\chi_{para}$ and $\chi_{dia}$ reconstructed using the conventional and refined relaxometric constants in deep gray matter and white matter ROIs from the ULiege dataset at 7T. The putamen was excluded as it was only marginally covered by the slab. Relaxometric constants are reported in Hz/ppm.

| | Mean susceptibility (ppm) | | | |
|---|---|---|---|---|
| | $\chi_{para}$ | | $\chi_{dia}$ | |
| | Conventional ($D_{r,para} = 267$, $D_{r,dia} = 267$) | Refined ($D_{r,para} = 202$, $D_{r,dia} = 267$) | Conventional ($D_{r,para} = 267$, $D_{r,dia} = 267$) | Refined ($D_{r,para} = 202$, $D_{r,dia} = 267$) |
| Caudate | 0.046 ± 0.010 | 0.053 ± 0.011 | 0.006 ± 0.003 | 0.008 ± 0.004 |
| Putamen | - | - | - | - |
| Globus pallidus | 0.121 ± 0.014 | 0.138 ± 0.017 | 0.015 ± 0.007 | 0.027 ± 0.010 |
| Substantia nigra | 0.106 ± 0.022 | 0.121 ± 0.025 | 0.013 ± 0.006 | 0.023 ± 0.009 |
| Red nucleus | 0.094 ± 0.023 | 0.107 ± 0.026 | 0.016 ± 0.007 | 0.025 ± 0.008 |
| White matter | 0.023 ± 0.003 | 0.027 ± 0.003 | 0.042 ± 0.005 | 0.044 ± 0.005 |
